# Training text shapes DNA dependence in BioReason-style models

**DOI:** 10.64898/2026.12.01.770548

**Authors:** Adarsh Ramamurthy, Li Shen

## Abstract

Connecting DNA encoders to large language models offers a route to genome reasoners that interpret sequence in biological context. A central challenge is ensuring that predictions draw on DNA when accompanying text offers an easier route to the answer. We evaluated released BioReason checkpoints and trained BioReason-style models to examine how training text shapes DNA use and whether combining the inputs improves prediction. On the KEGG variant-to-disease benchmark, models relied strongly on gene names and showed limited DNA dependence under the benchmark’s substring-match scoring. On ClinVar, models made predictions that substantially depended on DNA for genes absent from training. Yet combining DNA embeddings with text did not consistently outperform single-input baselines across the two tasks, despite an advantage over text-only LLMs on the KEGG held-out-question split. Controlled experiments linked DNA dependence to the reliability of a text hint during training: more reliable hints reduced reliance on DNA. A nearly perfect hint left useful DNA-based predictions after its removal, whereas a perfectly reliable hint left performance at chance. Written explanations provided another source of influence. When we supplied explanations generated for other examples while keeping the original inputs fixed, forced-choice answers strongly followed the inserted explanations, even after explicit label statements were removed. These findings show that combining DNA embeddings with predictive text can reduce reliance on DNA without consistently improving prediction over single-input baselines. For developers of genome reasoners, this makes it essential to test whether models use the supplied DNA, whether combining DNA with text improves predictive performance, and whether explanations are grounded in the supplied evidence.

## Introduction

Interpreting a genetic variant often requires combining information from its DNA sequence with knowledge of the gene and its biological context. Genome reasoners seek to bring these sources together in models that predict an outcome and explain it. Connecting a DNA encoder to a large language model (LLM) provides one approach, but leaves an important question: when does the sequence contribute to the answer, and when does accompanying text make it largely redundant? DNA foundation models such as the Nucleotide Transformer (NT) [1] and Evo 2 [2] provide sequence representations that support predictions of regulatory activity and variant effects. Models that connect these representations to an LLM can take DNA together with a question and biological text and return an answer in natural language, often preceded by a written explanation. We refer to these models as DNA-LLMs. BioReason [3] is one example, reporting high accuracy on variant-to-disease questions derived from KEGG pathways [4, 5]. ChatNT [6] follows a related design.

High accuracy alone does not reveal how much each input contributes. In BioReason, the prompt contains a gene name and a pathway description, which may be sufficient to identify the disease. Such context can be useful biological evidence, but it can also let a model bypass the DNA in tasks intended to test sequence interpretation. Related shortcuts have been documented in natural-language inference and visual question answering [7–12]. Feature competition offers one explanation: a model’s use of an input depends on both its predictive value and how readily the model can learn from it [13–16]. In variant benchmarks, shared gene identities between training and test examples can further obscure whether predictions generalize beyond familiar gene-level associations [17, 18]. Evaluating these models therefore requires testing DNA dependence as well as whether combining DNA with text improves prediction over either input alone.

Written explanations raise a separate question about the evidence supporting an answer. An explanation may sound biologically plausible without faithfully describing how the model used its inputs [19, 20]. Intervening on the explanation can test whether changing it changes the answer [21]. Establishing that influence, however, does not show that the explanation is grounded in the supplied DNA; its biological claims also need to be checked against the input.

In independent, concurrent work, Fang et al. [22] examined six biological reasoning models across DNA, protein and single-cell tasks. They reported limited DNA dependence in BioReason on KEGG and discrepancies between generated reasoning traces and biological inputs. Across models, they associated the availability of predictive training text with reduced biological-input use. These findings motivate a closer examination of the conditions under which BioReason-style models use DNA. In particular, varying the predictive value of training text within a fixed task and model configuration can help distinguish its effect from differences between benchmarks or architectures.

Here, we evaluate released BioReason checkpoints and train BioReason-style models to examine how predictive text affects DNA dependence and whether combining DNA with text improves prediction over either input alone. We study KEGG variant-to-disease prediction and ClinVar [23] pathogenicity classification, including evaluation on genes absent from training. By varying the reliability of a training hint and perturbing inputs at evaluation, we distinguish reliance on DNA when text is present from predictive performance after the text cue is removed. We also intervene on written explanations to test their influence on answers and assess whether their biological claims are grounded in the supplied DNA. These experiments address practical questions for developing genome reasoners: how training inputs shape DNA use, when combining inputs improves prediction, and what generated explanations can tell us about the evidence supporting an answer.

## Results

We evaluated whether predictions from released BioReason checkpoints and newly trained BioReason-style models depended on DNA, accompanying text or generated explanations (Fig. 1). We studied KEGG variant-to-disease prediction and ClinVar pathogenicity classification, including evaluation on genes absent from training in both tasks.

**Fig. 1.**
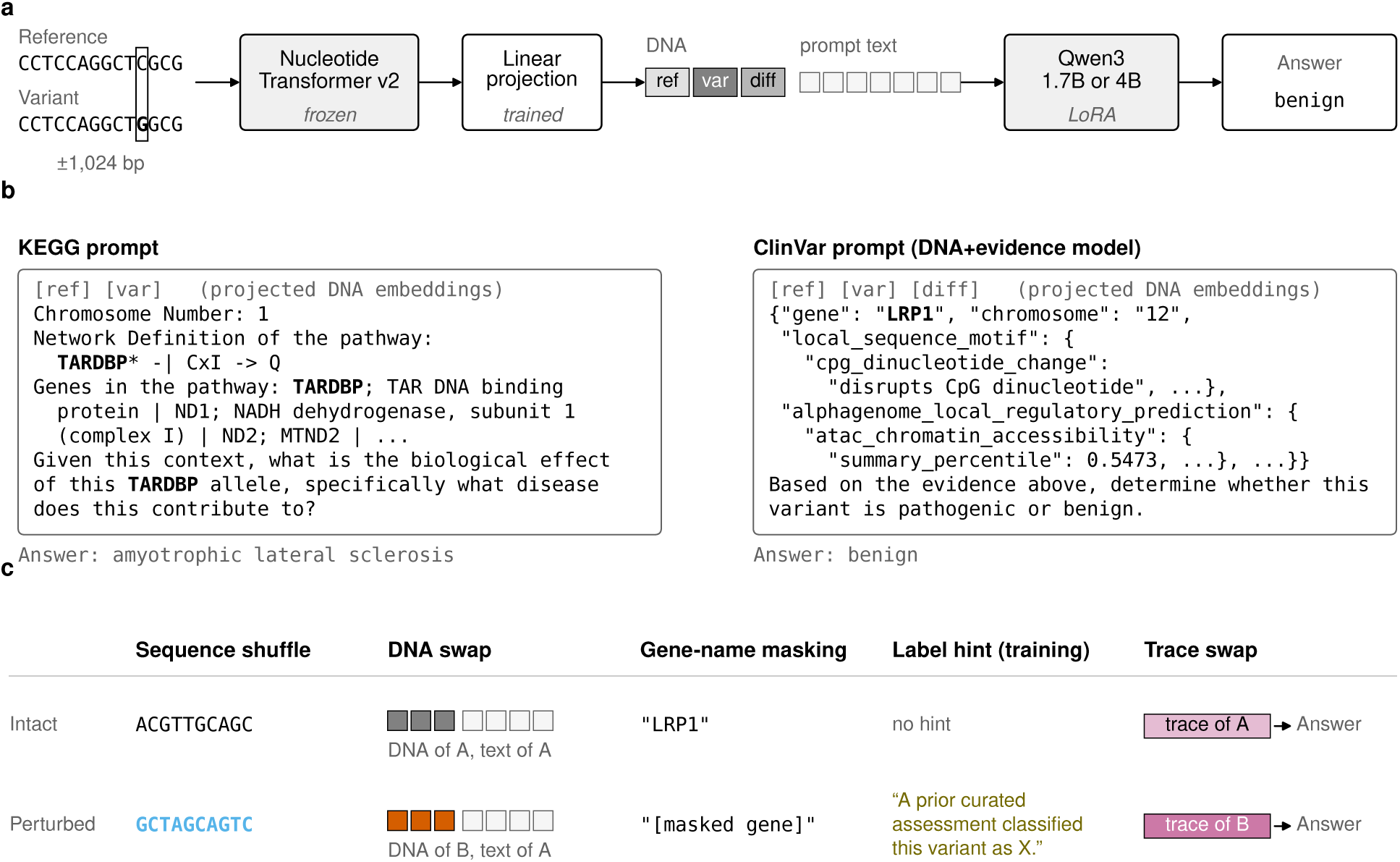
BioReason-style DNA-LLM, example prompts and input perturbations. **a,** Architecture. A frozen Nucleotide Transformer v2 embeds the reference and variant sequences (about 1 kb on each side of the variant; the DNA letters shown are illustrative), a trained linear projection maps the embeddings to the input space of the LLM, and Qwen3 fine-tuned with LoRA generates the answer. The DNA input of the ClinVar models has three parts (ref, reference; var, variant; diff, variant minus reference), and that of the KEGG models has the first two. Reasoning models write a trace before the answer. **b,** Example prompts of the two tasks, shown verbatim and truncated (. . .). [ref], [var] and [diff] mark the positions of the DNA input in the prompt: they hold the projected NT embeddings of the reference sequence, the variant sequence and their difference (computed in NT embedding space), not DNA letters, and the model never receives the DNA as text. The KEGG prompt names the gene (bold) and lists its pathway, and the answer is a disease name. The ClinVar prompt of the DNA+evidence model contains the gene, the chromosome and an evidence record of sequence-motif features and AlphaGenome predictions, and the answer is benign or pathogenic. The DNA-only model receives only the DNA and the question “Based on the reference and variant DNA sequences, determine whether this variant is pathogenic or benign.” **c,** Perturbations used in this study, each shown as the intact and the perturbed input. Sequence shuffle permutes the bases of the sequence before encoding. DNA swap replaces the DNA of an example A with that of another test example B from a different gene with a different label. Gene-name masking replaces the gene symbol, its description and the chromosome. The label hint is added during training and is correct with probability *r* (hint reliability). Trace swap replaces the reasoning trace with the trace written for another example.

To assess DNA dependence, we shuffled sequences or replaced the reference and variant sequences with those of a donor example from a different gene with a different label, while keeping the text unchanged. We report the score with intact DNA minus the score with perturbed DNA as the DNA contribution. For DNA swaps, we also report the DNA follow rate: the percentage of initially correct predictions that changed to the donor’s label. These measures test dependence on the supplied sequence (Methods).

### Predominant reliance on gene information in KEGG prediction

We first examined whether the DNA contributes to the answers on the KEGG task, in which the prompt names the gene. We trained 1.7B and 4B DNA-LLMs on the released split (n = 290 evaluation questions) and a 1.7B DNA-LLM on the held-out-gene split (n = 292). Scored by substring match, as in the BioReason evaluation code (Methods), the accuracy with intact inputs was 92.8% (1.7B) and 94.8% (4B) on the released split and 72.3% on the held-out-gene split.

Perturbing the DNA had almost no effect on accuracy (Fig. 2a). Across the three models, the DNA contributions of sequence shuffle and DNA swap ranged from *−*1.7 to +1.4 percentage points (pp). None of the six differences was significant (smallest *P* = 0.36, exact McNemar’s test), and all six were statistically equivalent to zero within a margin of *±*5 pp (two one-sided tests, TOST). After a DNA swap, the answer almost never changed to the disease of the donor, with DNA follow rates of 0.0 to 1.4%. Adding a third perturbation, replicate training runs and a held-out-question split extended this analysis to 18 comparisons (Supplementary Note 1; Supplementary Note 2). None of the 18 was significant after Holm correction, and 13 were equivalent within *±*5 pp (Supplementary Table S3). Substring-match scoring accepts an answer that contains the correct disease name anywhere in its text. Under a stricter rule that requires an exact match, sequence shuffle reduced the accuracy of the released-split 1.7B model by 7.6 pp (Holm-adjusted *P* = 0.02) and that of the held-out-question 1.7B model by 5.4 pp, and the remaining comparisons changed by at most 3.4 pp (Supplementary Note 11; Supplementary Table S4). In 32 of the 33 questions that the released-split 1.7B model lost under exact match, the answer with shuffled DNA still contained the correct disease name but was followed by explanatory text or further diseases. Shuffled DNA therefore changed where the model stopped generating rather than which disease it named.

**Fig. 2.**
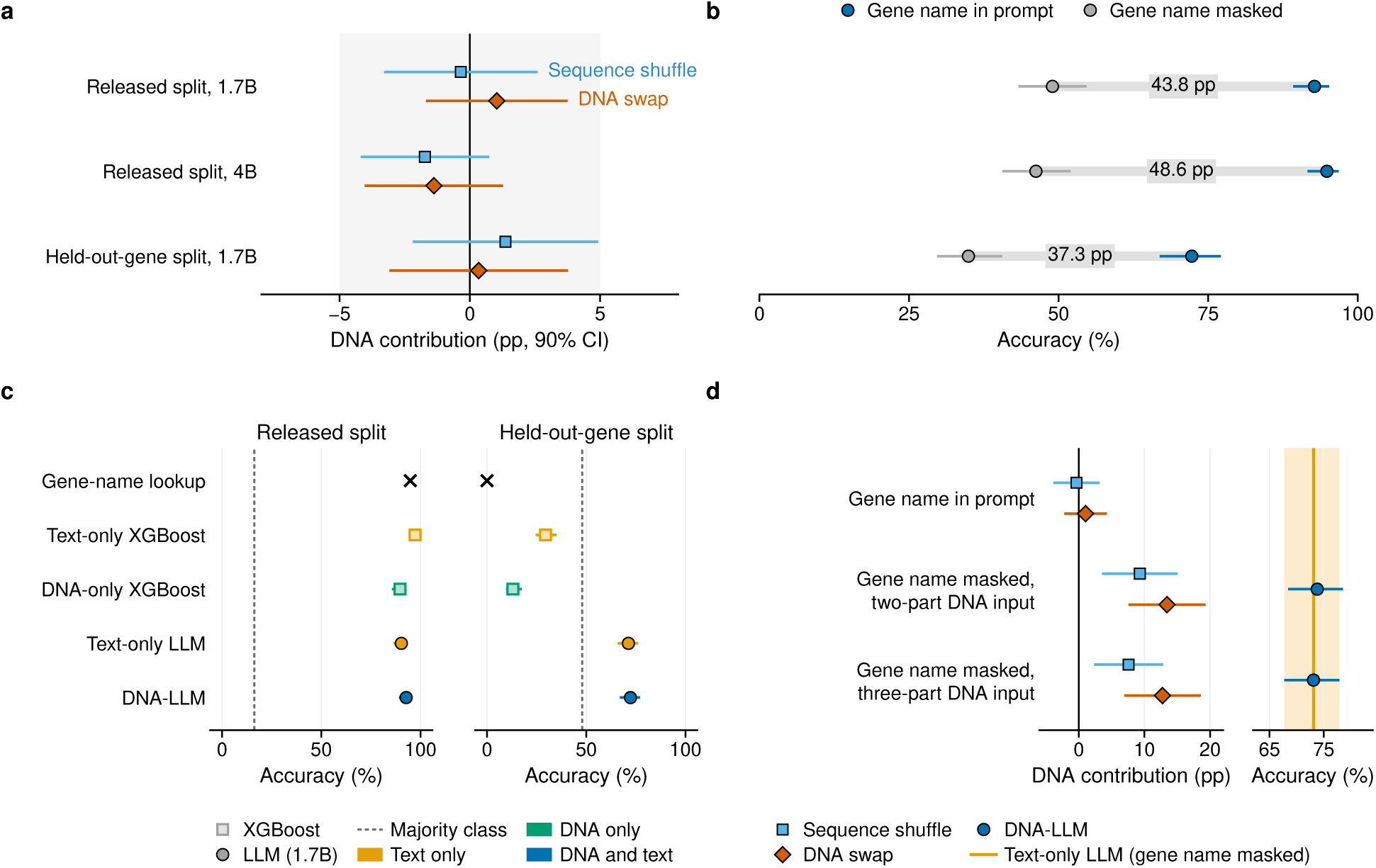
Predominant reliance on gene information in KEGG prediction. **a,** DNA contribution (accuracy with intact DNA minus accuracy with perturbed DNA) of the DNA-LLMs under sequence shuffle and DNA swap on the released split (1.7B and 4B; n = 290) and the held-out-gene split (1.7B; n = 292). Error bars show Wald 90% confidence intervals for paired accuracy differences. Intervals entirely within the shaded *±*5 percentage-point region meet the TOST equivalence criterion at *α* = 0.05 (Supplementary Table S3). **b,** Accuracy of the same models with the gene name in the prompt and with the gene name masked at test time. The number on each grey bar is the resulting drop in accuracy. **c,** Accuracy of baselines on each split (n = 290 and 292). The gene-name lookup answers with the disease most frequently associated with the gene in the training set. Text-only XGBoost uses the prompt text, and DNA-only XGBoost uses frozen NT embeddings. DNA-only XGBoost scored 89.7% on the released split. On the held-out-gene split, the gene-name lookup scored 0%, DNA-only XGBoost 13.0% and text-only XGBoost 29.5%, all below the majority-class accuracy of 47.9% (dashed lines; 16.2% on the released split); the remaining values are in Supplementary Table S5. **d,** Models trained and tested with the gene name masked (released split, n = 290; 1.7B, one model per setting). Left, DNA contribution under sequence shuffle and DNA swap; the top row is the model trained with the gene name, for reference. Right, accuracy of the gene-masked DNA-LLMs compared with a text-only LLM trained on the same gene-masked prompts (orange line and band; Supplementary Table S7). Error bars and bands, 95% CIs (Wilson for accuracies, Wald for paired differences) except in a.

In contrast, the models depended strongly on the gene name. Masking the gene name in the prompt reduced accuracy by 37.3 to 48.6 pp in the same three models (*P <* 10*^−^*^22^ for each, exact McNemar’s test; Fig. 2b). The reason is apparent from simple baselines that do not use DNA (Fig. 2c). In the released training set, most genes are associated with a single disease. A lookup table that assigns to each evaluation question the disease most frequently associated with its gene in the training set reached 94.8% accuracy, and 99.7% of the evaluation questions are identical to a training question. At most 5.2 pp of accuracy therefore remains for the DNA to contribute. XGBoost [24] trained on the prompt text alone reached 97.2%, which is higher than both DNA-LLMs, and a 1.7B text-only LLM reached 90.3%, compared with 92.8% for the DNA-LLM. On the held-out-gene split, where the lookup table scores 0% by construction, the text-only LLM reached 71.2%, compared with 72.3% for the DNA-LLM (*P* = 0.74; Supplementary Table S5).

We next asked whether the model would use DNA if the gene name were unavailable. To this end, we masked the gene name during training as well as at test time (Fig. 2d). The model trained in this way did use its DNA. On the released split, DNA swap reduced its accuracy by 13.4 pp (*P* = 1.7 *×* 10*^−^*^5^) and sequence shuffle reduced it by 9.3 pp (*P* = 0.0024), whereas the corresponding reductions for the model trained with the gene name, evaluated on the same DNA window, were 3.1 and 3.8 pp (Supplementary Note 3). After a DNA swap, 7.9% of the correctly answered questions changed to the disease of the donor (n = 214). However, using DNA did not improve accuracy. The gene-masked DNA-LLM reached 73.8%, compared with 73.1% for a text-only LLM trained on the same gene-masked prompts, and a model with a three-part DNA input gave the same result (Supplementary Table S7). The pathway text alone still identifies most labels: answering each gene-masked evaluation question with the label of the training question with the same masked text scored 92.1%. On the held-out-question split, both gene-masked DNA-LLMs scored below the text-only LLM (Supplementary Note 2).

The released BioReason (Evo 2) checkpoints [25] behaved the same way on the 145 held-out queries of the pathway-network split [22]. DNA perturbations changed their accuracy by at most 0.7 pp, whereas gene-name masking lowered it by 33.8 and 35.9 pp (Supplementary Note 4; Supplementary Table S6). The limited DNA dependence of the released checkpoints agrees with the concurrent findings of Fang et al. [22]. Our gene-masked retraining experiments show that removing the gene cue can increase DNA dependence, although this brought no accuracy gain over the pathway text.

### DNA dependence in ClinVar prediction under gene-disjoint evaluation

The KEGG results do not show whether a BioReason-style model is able to use DNA when it is needed. We therefore turned to the ClinVar task, in which no test gene occurs in training and the gene name cannot be used to look up the label (49,988 training and 9,998 test variants, both class balanced). We compared 1.7B DNA-LLMs receiving DNA and the question alone (DNA-only) with models also receiving the gene symbol, chromosome and an evidence record of AlphaGenome [26] predictions and sequence-motif features (DNA+evidence). Each model is one training run evaluated at its final checkpoint; replicate runs trained with different random seeds are reported in Supplementary Note 5.

The DNA+evidence model used its DNA (Fig. 3a,b). On the 1,000-variant test subset, a DNA swap changed the answer to the label of the donor for 72.3% of the correctly answered variants (n = 862). The DNA contribution was 60.0 pp under DNA swap and 27.0 pp under sequence shuffle (*P <* 10*^−^*^45^ for each, exact McNemar’s test on accuracy; Supplementary Table S8). In contrast to the KEGG models, masking the gene name reduced the macro-F1 of this model on the full test set by only 0.16 pp (gene-level bootstrap 95% CI *−*0.01 to 0.34 pp; permutation *P* = 0.068; Supplementary Table S9), as expected when no test gene has been seen in training.

**Fig. 3.**
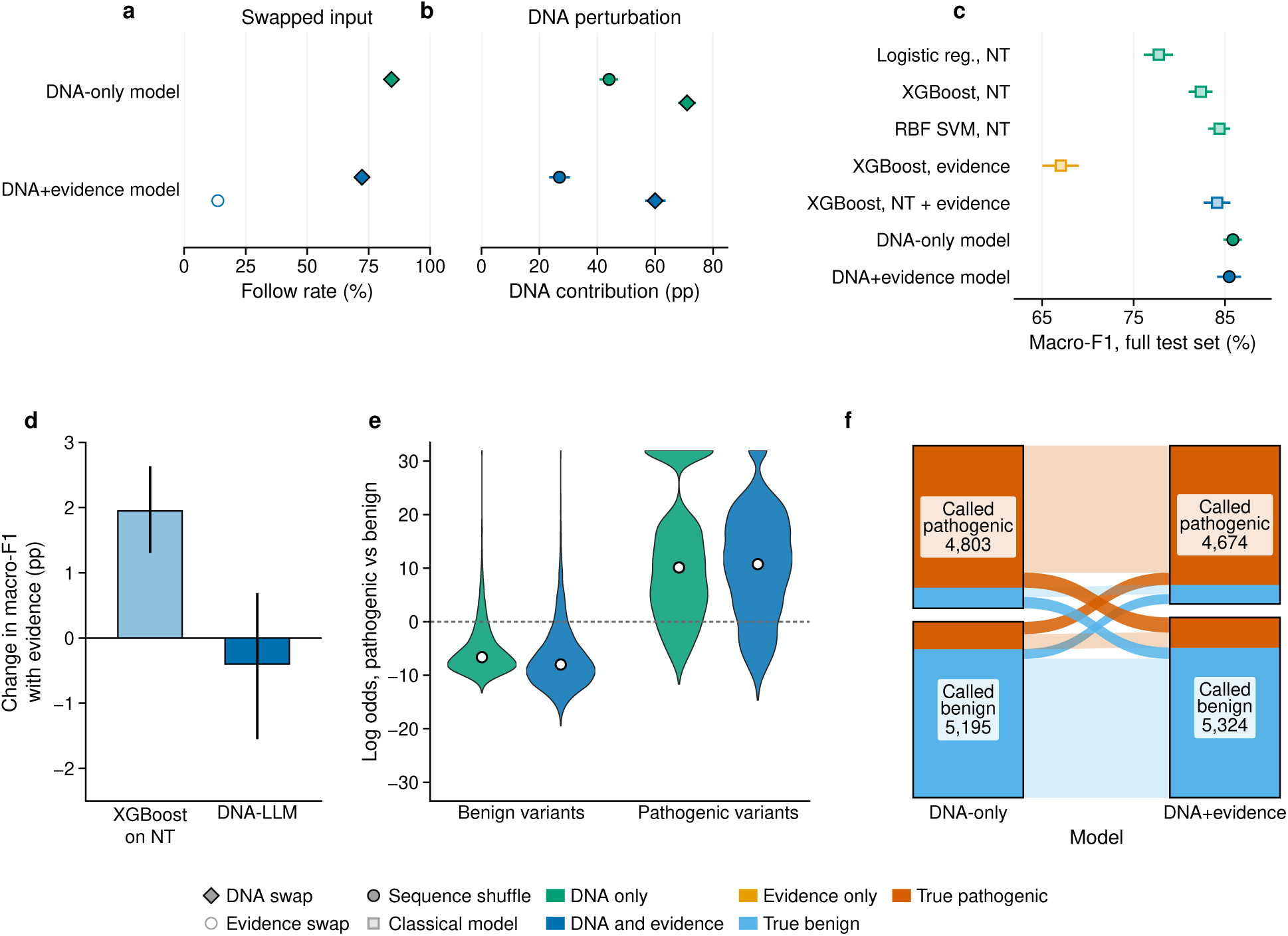
DNA dependence in ClinVar prediction under gene-disjoint evaluation. Both DNA-LLMs are 1.7B models, one training run each, evaluated at the final checkpoint; replicate runs are in Supplementary Table S8. **a,** Follow rates on the 1,000-variant test subset, among variants answered correctly with intact inputs (n = 865 for the DNA-only model and 862 for the DNA+evidence model). Diamonds, DNA follow rate: the percentage of answers that change to the label of the donor when the DNA is replaced by that of a test variant from a different gene with the opposite label. Open circle, evidence follow rate: the same percentage when instead the gene, chromosome and evidence record are replaced by those of the same donor and the DNA is kept. **b,** DNA contribution on the 1,000-variant test subset: macro-F1 with intact DNA minus macro-F1 under sequence shuffle (circles) or DNA swap (diamonds). **c,** Macro-F1 on the full test set (n = 9,998). Squares, classical models trained on frozen NT embeddings, on the evidence features or on both; circles, DNA-LLMs. **d,** Change in macro-F1 on the full test set when the evidence record is added: XGBoost on NT embeddings plus evidence features minus XGBoost on NT embeddings, and the DNA+evidence model minus the DNA-only model. **e,** Log odds of the pathogenic class for each test variant (n = 9,998), shown separately for benign and pathogenic variants: the log probability of the first answer token “pathogenic” minus that of “benign”. White dots, medians. Dashed line, 0 (equal probabilities). Values are capped at *±*32; variants whose “benign” probability was below numerical precision have infinite log odds and are drawn at +32 (948 pathogenic and 6 benign variants for the DNA-only model, 179 and 1 for the DNA+evidence model). **f,** Predicted class of each test variant (n = 9,998) for the DNA-only model (left) and the DNA+evidence model (right). Each model’s variants are divided into two blocks, called benign and called pathogenic, with heights proportional to the number of variants; the colors within each block give the true class, so the minority color in a block marks the model’s errors. Ribbons connect the two predictions of each variant and are colored by the true class; dark ribbons are the 1,419 variants whose predicted class changed between the models, and pale ribbons are variants with the same prediction. Error bars, 95% CIs (Wilson in a; gene-level bootstrap in b to d).

The DNA-only model shows how well the architecture performs from DNA alone. It reached a macro-F1 of 85.9% on the full test set (Fig. 3c), 1.5 pp above the best classical model trained on frozen NT embeddings, a support vector machine with an RBF kernel (84.4%; 95% CI of the difference 0.5 to 2.4 pp; gene-level permutation *P* = 0.003). Because the classical models used embeddings averaged over the sequence whereas the LLM receives the embedding of every token, part of this difference may be due to positional information. After a DNA swap, the DNA-only model changed its answer to the label of the donor for 84.3% of the correctly answered variants (n = 865). Its DNA contribution was 71.0 pp under DNA swap and 44.1 pp under sequence shuffle (*P <* 10*^−^*^73^ for each).

We then asked whether adding the evidence record to the DNA improved accuracy. For a classical model it did: adding the evidence features to XGBoost on NT embeddings raised macro-F1 by 1.9 pp, to 84.1% (gene-level permutation *P <* 10*^−^*^4^; Supplementary Note 7), although XGBoost on the evidence features alone reached only 67.0%. For the LLM it did not (Fig. 3d). The DNA+evidence model reached a macro-F1 of 85.5%, 0.4 pp below the DNA-only model (95% CI *−*1.5 to 0.7 pp; gene-level permutation *P* = 0.55). In replicate training runs, the difference was *−*0.8 pp (replicate A) and +0.9 pp (replicate B), so its sign was not consistent across training runs (Supplementary Note 5).

The similar macro-F1 does not mean that the two models made the same predictions. They disagreed on 1,419 of the 9,998 test variants (14.2%; Fig. 3f): the DNA+evidence model corrected 690 errors of the DNA-only model and introduced 729 new ones (331 and 286 among benign variants, 359 and 443 among pathogenic variants). Both models assigned probabilities close to 0 or 1 to most variants, and adding the evidence record made the predictions slightly more confident (Fig. 3e). The share of variants whose predicted class had a probability above 0.99 rose from 73.9% to 79.1% (two-sided Wilcoxon signed-rank test on the paired confidence, *P* = 8.4 *×* 10*^−^*^80^), and the median log odds of the pathogenic class moved from *−*6.6 to *−*8.0 for benign variants and from 10.1 to 10.8 for pathogenic variants. This change came from benign variants, for which the probability of the true class was higher with evidence for 67.1% of variants (*P* = 1.8 *×* 10*^−^*^49^); for pathogenic variants it did not change (*P* = 0.15).

Although the evidence record did not improve macro-F1, it reduced the reliance of the model on DNA. Compared with the DNA-only model, the DNA follow rate of the DNA+evidence model was 12.0 pp lower (72.3% vs 84.3%), and its DNA contribution was 11.0 pp lower under DNA swap (60.0 vs 71.0 pp) and 17.1 pp lower under sequence shuffle (27.0 vs 44.1 pp; Fig. 3a,b). Replicates A and B gave the same ordering (Supplementary Table S8). To test how much the DNA+evidence model relies on the evidence record itself, we applied the reverse perturbation, an evidence swap, in which the gene, chromosome and evidence record were replaced with those of the same donor while the variant’s own DNA was kept (Methods). Under the evidence swap, the answer changed to the label of the donor for 13.7% of the correctly answered variants (95% CI 11.6 to 16.1%; n = 862), and macro-F1 fell by 9.0 pp (95% CI 6.7 to 11.4; gene-level permutation *P <* 10*^−^*^4^), compared with 72.3% and 60.0 pp under the DNA swap (Fig. 3a). The DNA+evidence model therefore used the evidence record, but when the record and the DNA indicated different labels, it followed the DNA for most variants. A model trained with evidence records taken from randomly chosen variants of other genes is described in Supplementary Note 7; it learned to ignore the record and relied on its DNA almost as much as the DNA-only model did.

One caveat applies to the interpretation of the DNA swap on ClinVar. The molecular consequence of a variant is strongly associated with its label. Predicting the majority label of each consequence class reached 93.2% accuracy on the 6,296 test variants with an annotated consequence, which is higher than the 85.4% of the DNA-only model on the same variants (Supplementary Table S11). Because a DNA swap replaces the entire reference and alternative sequence pair, it changes both the nucleotide substitution and its sequence context. The resulting answer change demonstrates dependence on DNA, but does not establish whether the model distinguishes individual variants beyond broad consequence classes (Supplementary Note 12). With this caveat, we conclude that the BioReason architecture uses DNA when the label cannot be obtained from the gene name, and that informative text reduces this use without improving macro-F1.

### Reduced DNA dependence with increasing training-hint reliability

The results above suggest that a model relies less on DNA when the text in its training prompts predicts the label. To test this directly, we varied how reliably a piece of text predicts the label while keeping the model and the task fixed. We added to the prompt of 1.7B DNA-only models the sentence “A prior curated assessment classified this variant as X”, in which X was the correct label with probability *r* and the incorrect label otherwise. We refer to *r* as the hint reliability. We trained one model for each value of *r* from 0.5 (an uninformative hint) to 1 (an always-correct hint) on 10,000 ClinVar variants, together with a model that was never shown a hint (Methods). Each model was evaluated on the 1,000-variant test subset under several conditions: with the hint as in training, with swapped or shuffled DNA and the hint as in training, with an always-wrong hint, and with the hint removed (Fig. 4; Supplementary Table S12).

**Fig. 4.**
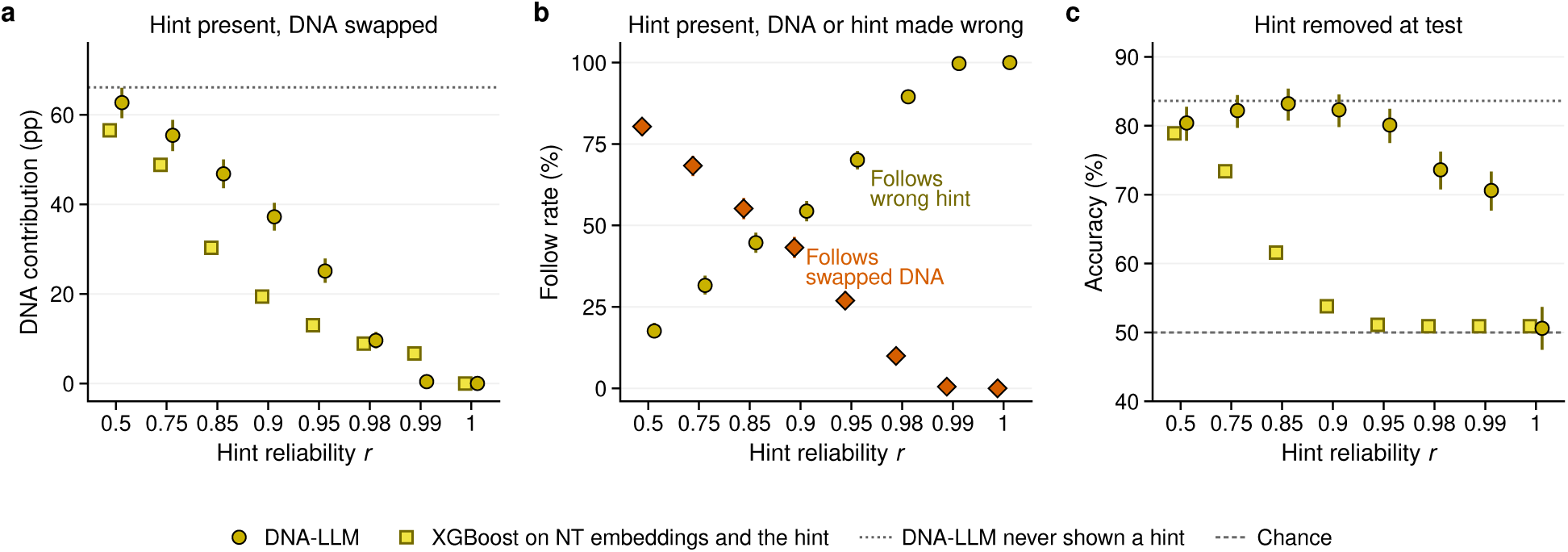
Reduced DNA dependence with increasing training-hint reliability. One 1.7B DNA-LLM (DNA-only prompt) was trained for each hint reliability *r* with the hint “A prior curated assessment classified this variant as X” and evaluated on the 1,000-variant test subset (n = 1,000 per model). The x axis is ordinal. Dotted lines, the DNA-LLM that was never shown a hint. **a,** DNA contribution with the hint present as in training: accuracy with intact DNA minus accuracy with swapped DNA. **b,** Conflicts between the two inputs, with the hint present. Diamonds, DNA follow rate: percentage of answers that change to the label of the swapped DNA, among variants answered correctly with intact inputs (n = 825 to 1,000). Circles, percentage of answers that follow an always-wrong hint during testing (n = 1,000). **c,** Accuracy with the hint removed at test time (50.6% at *r* = 1, close to chance). Squares in a and c, XGBoost trained on NT embeddings with the hint as an additional feature. In c, the hint feature of the trained XGBoost model is set to missing at test time, without retraining (Methods); at *r ≥* 0.95 this model calls nearly every variant pathogenic (50.9 to 51.1% accuracy). Error bars, 95% CIs (gene-level bootstrap in a; Wilson in b and c).

The more reliable the hint was during training, the less the model relied on its DNA (Fig. 4a). The model that was never shown a hint had a DNA contribution of 66.1 pp under DNA swap. For the models trained with a hint, the DNA contribution decreased from 62.7 pp at *r* = 0.5 to 25.1 pp at *r* = 0.95 and 9.6 pp at *r* = 0.98 (*P <* 10*^−^*^26^ for each, exact McNemar’s test). At *r* = 0.99 it was 0.4 pp (95% CI *−*0.1 to 0.9; *P* = 0.22), and at *r* = 1 a DNA swap did not change a single answer. The two inputs can also be set against each other (Fig. 4b). As *r* increased, the DNA follow rate decreased from 80.4% to 0.0%, whereas the percentage of answers that followed an always-wrong hint during testing increased, reaching 89.5% at *r* = 0.98 and 99.7% at *r* = 0.99. The model therefore weighted the hint more heavily, and the DNA less heavily, as the hint became more reliable in training. Supplementary Fig. S4 shows the DNA follow rate of every model in this study on a single axis.

We next evaluated prediction from DNA after removing the hint at test time (Fig. 4c). Models trained with *r ≤* 0.95 reached 80.1 to 83.2% accuracy without the hint, close to the 83.6% of the model never shown a hint. At *r* = 0.98 and 0.99, accuracy without the hint decreased to 73.6% and 70.6%. The hint was wrong for only 1 to 2% of their training examples, yet these models retained above-chance accuracy after its removal. At *r* = 1, accuracy without the hint was 50.6%, close to chance. The model trained with *r* = 0.99 classified 70.6% of variants correctly from DNA alone, yet when the hint was present, swapping the DNA reduced its accuracy by only 0.4 pp. This model retained useful DNA-based predictions after hint removal while showing little DNA dependence when the hint was present. Models that were shown an always-correct hint in only 25 to 80% of the training examples retained 78.5 to 82.3% accuracy without the hint and followed the hint whenever it conflicted with the DNA (Supplementary Note 8).

For comparison, we trained XGBoost on NT embeddings with the hint as an additional feature (Methods). With the hint present, XGBoost relied less on the DNA than the LLM when the hint was unreliable, with a DNA contribution 6.2 to 17.8 pp below that of the LLM at *r* = 0.5 to 0.95 (Fig. 4a). To remove the hint from the trained XGBoost model in the same way as it was removed from the LLM prompt, we set the hint feature to missing at test time, without retraining (Fig. 4c). The accuracy of XGBoost without the hint fell faster than that of the LLM as *r* increased: it was 78.9% at *r* = 0.5, 61.6% at *r* = 0.85 and 53.8% at *r* = 0.9, and at *r ≥* 0.95 it was 50.9 to 51.1%, because the model then called nearly every variant pathogenic (50.9% of the subset is pathogenic). The LLM was therefore 8.8 to 29.0 pp more accurate than XGBoost without the hint at *r* = 0.75 to 0.99 (gene-level bootstrap 95% CIs excluding zero; exact McNemar’s *P ≤* 3 *×* 10*^−^*^7^), and the two were equal at *r* = 1 (*−*0.3 pp, 95% CI *−*6.4 to 6.3). The DNA information is nevertheless still present in the trained trees. When the prediction of XGBoost was averaged over the two possible values of the hint, its accuracy remained between 76.6 and 79.8% at every *r*, and a model retrained with the hint missing on 20% of training rows reached 78.0 to 80.7% (Supplementary Note 8). Both remedies require either knowing which feature carries the hint or retraining the model, and neither can be applied to the LLM. In summary, within a single task, the reliability of a text hint during training determined how much the model relied on DNA, and an always-correct hint produced a model that performed at chance without it.

### Influence of reasoning traces on final predictions

Finally, we examined the step-by-step reasoning trace that BioReason is trained to write before its answer, and how this trace relates the inputs to the answer. The KEGG models described above were trained on the reasoning traces of the BioReason dataset and write a trace before answering. For ClinVar, we trained 1.7B and 4B reasoning models on traces written by a teacher model, the open-weight LLM gpt-oss-120b [27], which was given the DNA+evidence prompt and the correct label of each training variant (46,168 training variants after filtering; Methods). Because the teacher knew the label, every training trace argues for the correct answer, in the same way that a hint with *r* = 1 states it. The experiments below therefore test whether the answer depends on the trace. They do not assess whether the reasoning in the trace is biologically correct.

Training the model to reason did not improve prediction. On the 1,000-variant test subset, the DNA+evidence model without reasoning reached a macro-F1 of 86.2%. The 1.7B reasoning model reached 83.6% (difference 2.6 pp, 95% CI 0.0 to 5.4; gene-level permutation *P* = 0.061), and the 4B reasoning model reached 80.1% (6.1 pp, 95% CI 3.6 to 8.7; *P <* 10*^−^*^4^; Supplementary Table S9). Reinforcement learning improved the accuracy of the 4B reasoning model, which nevertheless remained below that of the model without reasoning (Supplementary Note 10). Step-by-step reasoning has been shown to improve accuracy mainly on mathematical and symbolic problems [28, 29], and our results indicate that this benefit does not necessarily extend to variant classification.

Substituting the trace causally influenced the answer (Fig. 5a). In a trace swap, performed at test time, we replaced the trace of each variant with the trace that the model had written for a donor variant with the opposite answer, kept the DNA and evidence of the original variant, and asked the model to choose between the two labels. Among the variants that were answered correctly with their own trace, the answer followed the inserted trace in 100% of cases for both models (n = 836 and 801). This was not due to the sentences of the trace that state the answer. When every sentence that names a label was removed from the donor trace, the answer still followed it in 98.1% (1.7B) and 99.8% (4B) of cases, because the remaining text still argues for the answer of the donor. When the model generated its answer freely after the inserted trace, the 1.7B model followed the trace for 97.4% of all 1,000 variants. The 4B model did not give a clear answer for 39.3% of variants and followed the trace in 99.8% of its clear answers.

**Fig. 5.**
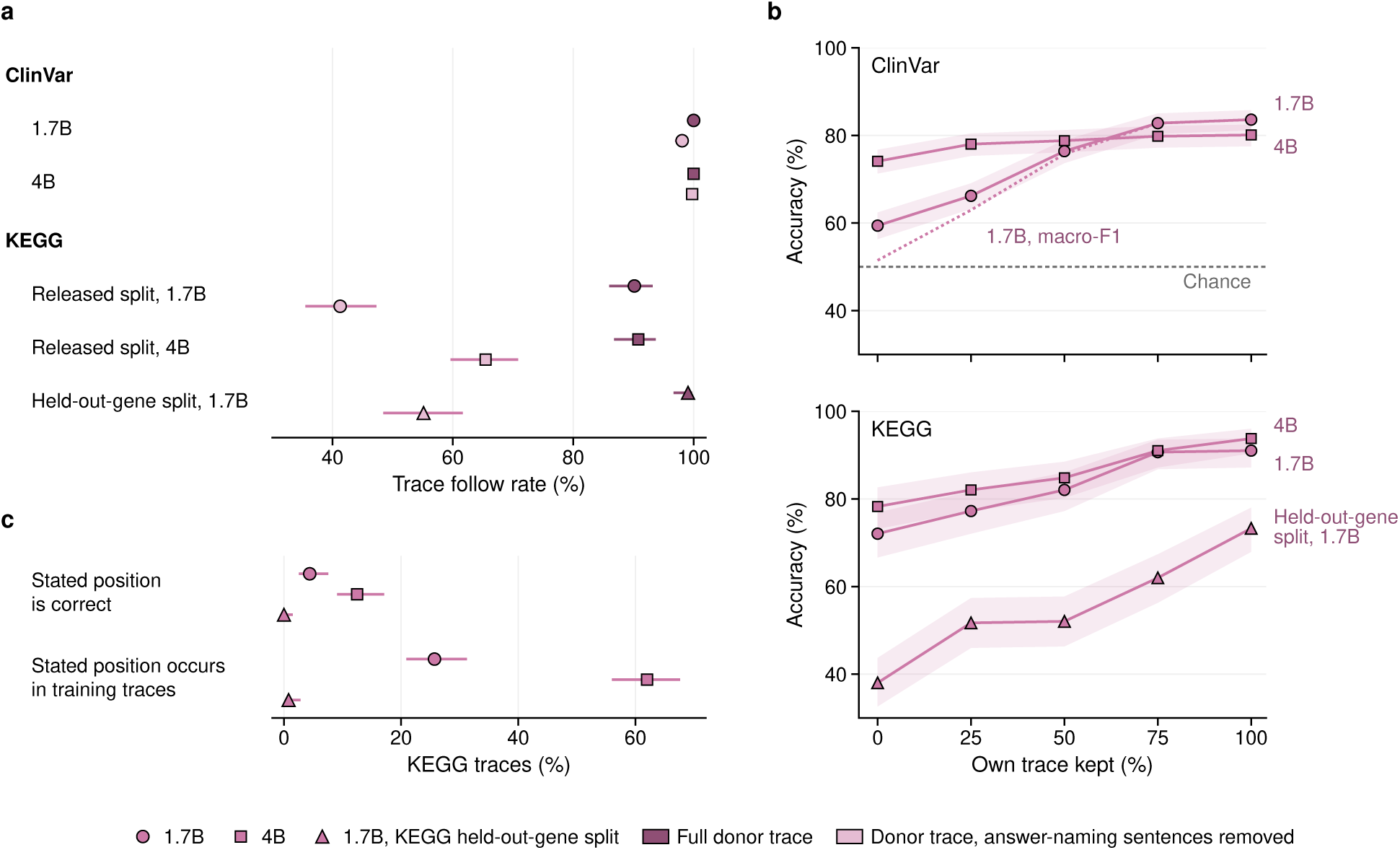
Influence of reasoning traces on final predictions. All tests were applied at test time to trained models. ClinVar models are DNA+evidence reasoning models evaluated on the 1,000-variant test subset; KEGG models are on the released split unless indicated. **a,** Trace swap. The trace of each example was replaced with the trace written for a donor example with a different answer, and the model chose among the labels. The trace follow rate is the percentage of answers equal to the answer of the donor trace, among examples answered correctly with the model’s own trace (n = 836 and 801 for ClinVar 1.7B and 4B; 264, 272 and 214 for the KEGG models). Light markers, donor trace from which every sentence that names an answer was removed (a label for ClinVar, a candidate disease for KEGG). **b,** Trace truncation. Accuracy when the model answers after the first 0 to 100% of its own trace. Dotted line, macro-F1 of the ClinVar 1.7B model, for which 89.5% of the answers without a trace were pathogenic; for the 4B model, macro-F1 is within 0.1 pp of accuracy. ClinVar, n = 1,000; KEGG, n = 290, 290 and 292. **c,** Statements about the variant in the traces that the KEGG models wrote with intact DNA. Among traces that state a genomic position (n = 272, 263 and 253), the percentage in which the stated position is correct and the percentage in which it occurs verbatim in the training traces. Statements about alleles and indels are in Supplementary Table S14, and statements under perturbed DNA are in Supplementary Fig. S2. Error bars and bands, Wilson 95% CIs. The teacher that wrote the ClinVar training traces knew the label.

The KEGG models also followed an inserted trace, in 90.2 to 99.1% of the correctly answered questions on the released and held-out-gene splits (Fig. 5a). When every sentence that names a candidate disease was removed from the inserted trace, they still followed it in 41.3 to 65.4% of cases. The results for the held-out-question split and for the released BioReason (Evo 2) checkpoints are given in Supplementary Table S13.

The ClinVar reasoning models nevertheless used their DNA. When the DNA was swapped and the model wrote its own trace, the answer changed to the label of the donor for 68.8% (1.7B) and 55.2% (4B) of the correctly answered variants, compared with 72.3% for the DNA+evidence model without reasoning. Together, the DNA-swap and trace-swap experiments show that both the DNA input and the supplied trace can influence the final answer.

To estimate how much of the answer depends on the trace, we truncated the trace at test time, without retraining the model. The model was asked to answer after only the first 0, 25, 50, 75 or 100% of the trace that it had written (Fig. 5b; Supplementary Table S13). For the ClinVar 1.7B model, accuracy increased from 59.4% with no trace to 83.6% with the full trace. Because 89.5% of its answers without a trace were “pathogenic”, the accuracy without a trace mainly reflects a bias toward one label. The 4B model depended less on the trace. It reached 74.1% with no trace and 80.1% with the full trace, and its macro-F1 with 25 to 75% of the trace was within 2.1 pp of the full-trace value. On KEGG, accuracy increased by 16 to 35 pp from no trace to the full trace, both for our models on the released and held-out-gene splits and for the released BioReason (Evo 2) checkpoints on the 145 held-out queries.

Because the answer depends on the trace, we next asked whether the trace reflects the input, starting with the genomic position of the variant that it states. The DNA statements in KEGG traces did not match the input, consistent with the concurrent trace audit of Fang et al. [22] (Fig. 5c; Supplementary Table S14). Traces stated a genomic position in 87 to 94% of cases, and the stated position matched the variant in 0.0 to 12.5% of those. The stated position also appeared verbatim in training traces for 26% (released 1.7B) and 62% (released 4B) of traces, against 0.8% on the held-out-gene split, which fits positions recalled from training. Because the evaluation genes of the held-out-gene split have no training traces, this pattern suggests that the models memorize positions associated with a gene during training and reproduce them for other variants of that gene, instead of deriving the position from the input. ClinVar traces, whose claims can be checked against the evidence record in the prompt, matched it in 99.8 to 100% of categorical claims and 96.8% of numerical values (both reasoning models, intact DNA). In both tasks, therefore, the answer of a reasoning model followed its written trace; the ClinVar models still followed swapped DNA, whereas the DNA statements in KEGG traces were not grounded in the input.

## Discussion

BioReason-style models can make predictions that depend substantially on DNA, yet rely little on it when accompanying text reliably predicts the answer. Training text therefore needs to be evaluated for its effect on DNA use, even when a model predicts well from DNA alone. Training schedules may also affect this dependence: a DNA+evidence model initialized from a trained DNA-only model retained a higher DNA follow rate than models trained from the base LLM (Supplementary Note 7). This observation motivates testing whether learning from sequence before introducing predictive text helps retain DNA use, although the experiment did not establish a gain in predictive performance.

The hint experiments separate reliance on DNA in the presence of text from predictive performance after that text is removed. Reduced DNA dependence after training with a perfectly reliable hint is consistent with the proposal that an input which reduces training loss to nearly zero leaves little gradient signal for learning from other inputs [30]. Chance-level accuracy after hint removal also does not establish that the model learned nothing from DNA, because removal changes the prompt distribution. When the hint was removed from XGBoost as it was from the LLM, by setting it to missing at test time, XGBoost lost accuracy at a lower hint reliability than the LLM. From *r* = 0.95 upward, a missing hint acted as a fixed pathogenic hint and XGBoost called nearly every variant pathogenic, whereas the LLM trained with *r* = 0.95 still reached 80.1% (Fig. 4c). The fitted trees nevertheless retained predictive information from the NT embeddings at every hint reliability, as shown by averaging their outputs over the two hint values or by refitting with the hint missing on part of the training rows (Supplementary Note 8). Neither procedure is equivalent to evaluating a model with its hint omitted. With the hint set to 0, another value never seen in training, XGBoost accuracy also declined as training-hint reliability increased. How much DNA information a model appears to retain after the hint is removed therefore depends on how the missing input is represented and how predictions are obtained, for the LLM as well as for XGBoost.

The KEGG results suggest that the information shared by DNA and text also matters. In the released KEGG training set, the most frequent disease label for each gene is correct for 94.9% of questions (93.9% in the held-out-gene split). This is close to the reliability of the *r* = 0.95 hint, which still left a substantial DNA contribution on ClinVar (Fig. 4a), whereas KEGG models showed limited DNA dependence under substring-match scoring. On ClinVar, sequence can provide information about the variant that an imperfect hint does not capture. On KEGG, the disease label is largely associated with the gene, which the prompt already names. This redundancy offers an explanation for the preference for text. Linear probes could decode the label of the input DNA from internal representations of the KEGG models (Supplementary Note 9), showing that label information was available in those representations without establishing its use in the answer. Feature-competition studies likewise indicate that reliance on a feature depends on how readily it can be extracted as well as on its predictive value [14, 15]. Benchmarks intended to test sequence interpretation should therefore include cases in which DNA provides information that the text alone cannot supply.

Using both inputs is valuable only insofar as it serves the intended task. We use predictive synergy to mean an improvement over the better single-input model, and found no consistent benefit across KEGG and ClinVar. Text-only models matched or exceeded the combined models in several KEGG settings, although the combined models performed better than text-only LLMs on the unmasked held-out-question split (Supplementary Note 2). On ClinVar, adding biological evidence text reduced DNA dependence without a gain in macro-F1 over DNA alone, whereas adding the same evidence features improved XGBoost on NT embeddings. These comparisons assess predictive benefit without establishing whether the LLM integrates the inputs internally. For development, a higher DNA follow rate should therefore be assessed alongside performance on examples where sequence information is needed; greater sensitivity to DNA alone is not evidence of a better predictor.

Written explanations require a separate assessment of biological validity. The genomic positions stated in the KEGG traces were mostly incorrect and often also appeared in training traces. A plausible explanation can therefore contain claims unsupported by the input. The ClinVar explanation-generating models did not outperform the comparator trained without explanations, although differences in training examples prevent this comparison from isolating the effect of reasoning training. Establishing the added value of reasoning training requires matched comparisons that test whether intermediate steps are biologically valid and improve prediction.

Trace interventions test influence on the answer, which is distinct from biological validity. Under forced choice, the reasoning models followed an inserted trace in nearly every ClinVar case. The supplied trace therefore causally influences the answer, but this does not establish that a model’s own trace faithfully describes how it used DNA [19, 21]. Because the teacher that generated the training traces saw the correct label, those traces provided a reliable answer cue; rationales written with the label in view are known to carry label information [31, 32]. The reasoning models also followed swapped DNA in more than half of correctly answered cases when they generated their own traces. These experiments do not distinguish whether DNA influences the answer through the written trace, directly during answer generation, or both. For training explanations, the availability of the target label to the teacher is therefore a potential source of shortcuts that should be audited alongside factual accuracy.

Our study and the independent, concurrent work of Fang et al. [22] both identify limited DNA dependence on KEGG and unreliable biological statements in generated traces. Our DNA swaps and their evidence conflicts test which input the answer follows when sources disagree. Fang et al. evaluated a broader set of biological models and tested auxiliary sequence supervision. Our hint experiments vary the reliability of an explicit text cue within a fixed task and model configuration, while the gene-disjoint ClinVar experiments establish substantial DNA dependence in this architecture family and test how the evidence record alters it by swapping either input. These observations connect genome-reasoner development to established problems of language priors in visual question answering [11, 12], greedy learning in multimodal networks [13] and hypothesis-only prediction in natural-language inference [8, 9].

Several evaluation practices follow from these findings. Training and test sets should be separated by entities that allow text to reveal the answer, including genes in variant benchmarks [17, 18]. Comparisons with DNA-only and text-only models, lookup baselines and classical models on the same DNA embeddings can establish what the combined architecture adds. Input interventions should test which evidence a model follows when sources disagree and how predictions change when a source is removed. DNA swap and sequence shuffle provide complementary tests; shuffling embeddings after the encoder was the weakest perturbation in every model that used DNA (Supplementary Note 1), so relying on that intervention alone may underestimate dependence. Explanation evaluation should combine interventions on the trace with checks of its biological statements against the input.

The scope of the findings is limited to one architecture family, two tasks and two model sizes; the ClinVar DNA-only, DNA+evidence and hint experiments used the 1.7B model only. Each result in the main text comes from one training run per model, evaluated at its final checkpoint; replicate runs of the ClinVar DNA-only and DNA+evidence models gave the same conclusions (Supplementary Note 5). Each hint condition had one run, and the hint models shared their random draws. Comparisons between separately trained models are descriptive, and paired tests account only for evaluation-set variability. The hint states the label explicitly and does not represent every kind of predictive text; we did not vary the reliability of KEGG gene names. KEGG and ClinVar also differ in their input formats and data. KEGG models used a two-part DNA input, about 40 times less training data and a shorter DNA window at evaluation than in training, whereas ClinVar models used a three-part DNA input. These differences limit attribution of the contrast between tasks to any single factor.

The evaluations also have limits. KEGG accuracy uses substring-match scoring, and exact-match scoring gives larger sequence-shuffle effects for the 1.7B models. ClinVar DNA swaps replace the entire reference and alternative sequence pair, so they do not isolate sensitivity to a particular substitution from dependence on its sequence context or broad consequence class. The trace experiments primarily use forced-choice answers and label-informed training traces; they establish answer dependence on supplied traces, not the correctness of the reasoning. The parser used to extract biological statements from KEGG traces was not validated manually. Finally, *P* values outside the family of KEGG DNA tests were not corrected for multiple testing.

For genome-reasoner developers, the next step is to test whether changes to training schedules or input combination improve prediction where sequence and text provide complementary information. A useful improvement should preserve sensitivity to relevant DNA differences while producing biological claims supported by the input. These are criteria for evaluating future models; the training strategy that best meets them remains to be established across architectures and tasks.

## Methods

### DNA-LLM architecture and inputs

All models followed the BioReason design [3]. The DNA encoder was the frozen Nucleotide Transformer (NT) v2 500M multi-species model [1] (Hugging Face identifier InstaDeepAI/nucleotide-transformer-v2-500m-multi-species), and a trainable linear projection mapped each NT output embedding to the hidden size of the language model, Qwen3-1.7B or Qwen3-4B [33]. The projected vectors replaced the embeddings of reserved placeholder tokens in the prompt. In the two-part DNA input (KEGG, as released), the projected embeddings of the reference and variant sequences were placed one after the other. In the three-part DNA input (ClinVar and one KEGG experiment), a third part held the difference between the variant and reference embeddings, computed in NT space before the shared projection. Text-only models used the same prompts without DNA placeholder tokens. Each example has a reference and a variant sequence centered on the variant, 4,096 bp long for ClinVar and 4,001 bp for KEGG substitutions (as released). ClinVar models were trained and evaluated on the central 2,048 bp, about 1 kb on each side of the variant. KEGG models were trained on the full window, as in the released BioReason code, and evaluated on the central 1,953 bp (1,024 bp removed from each end); Supplementary Note 3 repeats the KEGG evaluations on the full window.

### KEGG task and splits

We used the KEGG variant-to-disease dataset released with BioReason [3], which contains 1,449 questions with labels from KEGG [4, 5]. Each prompt contains the chromosome, the pathway network string, a list of pathway genes with descriptions and a question that names the gene; the training target is a reasoning trace followed by a disease name. The released split has 1,159 training, 144 validation and 146 test questions (Table 1), and we evaluated on the test and validation questions together (n = 290). We also built a held-out-gene split (1,157/144/148; n = 292), in which no evaluation gene occurs in training, and a held-out-question split (1,155/148/146; n = 294; Supplementary Note 2), in which no evaluation question text occurs in training. Majority-class accuracy on the evaluation sets was 16.2% (released), 47.9% (held-out-gene) and 27.9% (held-out-question). On the released split, the 290 evaluation questions name 70 genes, all of which occur in training. As a baseline, we built a gene-name lookup table that maps each gene to the disease label that occurs most often among the training questions naming that gene, and answers each evaluation question with the label of its gene. This lookup scored 94.8%, and 99.7% of evaluation questions duplicate a training question. On the held-out-gene split the lookup scored 0%. Applied to the training questions themselves, the same lookup was correct for 94.9% (released), 95.4% (held-out-question) and 93.9% (held-out-gene) of questions, which measures how reliably the gene name predicts the label within each training set.

**Table 1.** Tasks and data splits. For ClinVar, the number of genes is given in parentheses. KEGG results are reported on the validation and test questions combined (n = 290 for the released split and 292 for the held-out-gene split). Each ClinVar set is class balanced, and no gene is shared between sets. Perturbation tests on ClinVar, and all hint experiments, used a stratified subset of 1,000 test variants.

| Task and split | Prediction | Training | Validation | Test | Metric |
|---|---|---|---|---|---|
| KEGG, released split | Variant to disease (multiclass) | 1,159 | 144 | 146 | Accuracy |
| KEGG, held-out-gene split | Variant to disease (multiclass) | 1,157 | 144 | 148 | Accuracy |
| ClinVar, gene-disjoint split | Benign or pathogenic | 49,988 (4,538) | 5,000 (567) | 9,998 (1,111) | Macro-F1 |
| ClinVar, hint experiments | Benign or pathogenic | 10,000 | 1,000 | 1,000 | Accuracy |

### ClinVar task, split and prompts

Labels came from the ClinVar [23] variant summary file (variant_summary.txt.gz), downloaded from the NCBI FTP site in June 2026; the latest last-evaluated date in the file is 12 June 2026. We kept GRCh38 records of germline (or unspecified) origin with a review status of at least one star (criteria provided). Pathogenic and likely pathogenic variants were labeled pathogenic and benign and likely benign variants benign; variants of uncertain significance, conflicting classifications and non-disease assertions were excluded. We retained single-nucleotide variants (SNVs) and assigned whole genes to splits by stratified group 10-fold splitting, combining 7, 1 and 2 folds into the training, validation and test sets of the gene-disjoint ClinVar split. Within each set, pathogenic and benign SNVs were subsampled without replacement to equal numbers per class (random seed 42; targets of 50,000, 5,000 and 10,000 variants), and variants without a retrievable DNA window were dropped. The class-balanced sets contain 49,988 training variants (24,994 per class), 5,000 validation variants and 9,998 test variants (4,999 per class) from 4,538, 567 and 1,111 genes, with no gene shared between any two sets. Perturbation tests used a stratified 1,000-variant test subset (509 pathogenic).

The DNA-only prompt asked whether the variant is benign or pathogenic and named neither the gene nor the chromosome. The DNA+evidence prompt added the gene symbol, the chromosome and an evidence record, a JSON-formatted text field with two parts (an example is shown in Fig. 1b).

The first part held AlphaGenome [26] predictions of the variant’s local effect. Each variant was scored with the AlphaGenome API on a 1,048,576-bp interval centered on the variant, using the recommended set of variant scorers, which return one quantile-normalized effect score per output track (signed, with magnitude between 0 and 1). Tracks were grouped into seven assay categories: ATAC-seq, DNase-seq, transcription factor ChIP-seq, CAGE, PRO-cap, histone ChIP-seq and splice-junction usage; for splice junctions, only junctions whose both ends lay within 1 kb of the variant were kept. Each category was summarized by three entries: a summary score (the median absolute quantile score over its scored tracks), the number of tracks scored, and the three tracks with the largest absolute quantile score, each with its biosample, assay and signed score. A category with no scored track was written as “not available”.

The second part held four sequence-motif features computed from the reference and variant sequences within 150 bp of the variant: (i) whether the variant creates or destroys a GT or AG dinucleotide overlapping its position (a raw dinucleotide check, not an annotated splice site); (ii) whether it creates or destroys a CpG dinucleotide overlapping its position; (iii) the length and base of a homopolymer run of at least 4 bp containing the variant in the reference; and (iv) a transcription-factor binding change. For (iv), every position-specific scoring matrix in the JASPAR 2024 CORE vertebrates non-redundant collection [34] (pseudocounts from Biopython [35]) was scanned on both strands of the reference and variant sequences, at every offset whose footprint covers the variant. A binding site was called when its score reached 75% of the matrix’s maximum score. A matrix was counted as changed if it had a site in one sequence and not in the other. The record gave the changed matrix with the highest score, together with its score change (variant minus reference), and was left empty if no matrix changed. Variants without a sequence window for the motif scan received “not available”.

### Supervised fine-tuning

All LLMs were fine-tuned with LoRA [36] (rank 16, *α* = 32, Gaussian initialization) at a learning rate of 10*^−^*^4^ and batch size 1 on one GPU with DeepSpeed, with the projection trained jointly (Supplementary Table S2). Models were trained for 5 epochs (hint models, 3 epochs) and evaluated at the final checkpoint. Each result in the main text comes from one training run per model; replicate runs with different random seeds are reported in Supplementary Note 5.

### Decoding and scoring

All evaluations used greedy decoding. Sampled decoding (temperature 0.6, top-*p* 0.95) appears only in Supplementary Note 1 and Supplementary Note 6, where it is labeled. KEGG accuracy was scored by substring match, as in the KEGG evaluation script of the BioReason repository [3]: a prediction is correct if the gold disease name occurs anywhere in the text after the last “Answer:” marker, after both are lowercased and stripped of periods, commas, exclamation and question marks and quotation marks. Because this rule also credits answers that name several diseases, we repeated the DNA tests with exact-match scoring, which requires the text after the last </think> and “Answer:” (lowercased, punctuation removed) to equal the gold disease name. With intact inputs, exact-match accuracy was 40.7% (released 1.7B), 43.8% (released 4B) and 49.3% (held-out-gene 1.7B), compared with 92.8%, 94.8% and 72.3% under substring match (Supplementary Note 11). All KEGG accuracies in the main text use substring match unless marked exact match. For ClinVar we report macro-F1 over the two classes (chance 50%), and accuracy in the hint and GRPO analyses, in which the classes are nearly balanced.

### DNA and gene-name perturbations

All perturbations were applied at test time to trained models. Sequence shuffle applied one random permutation to the bases of the evaluated window, and the result was re-encoded with NT. For SNVs the same permutation was applied to reference and variant, which preserves base composition and the single mismatch but destroys sequence context. For KEGG indels and multinucleotide variants, the reference was written as A+R+C and the variant as A+V+C, and only the shared context A and C was permuted. DNA swap replaced the reference and variant sequences with those of a randomly chosen evaluation example from a different gene with a different label, keeping the text and the scored label of the original example. In KEGG prompts, gene-name masking replaced the gene symbol with “[masked gene]” wherever it occurred, the gene’s description in the gene list with “[masked]” and the chromosome with “not available”. In ClinVar prompts, it set the gene and chromosome of the evidence record to “not available”. Sequence shuffle, DNA swap and gene-name masking used fixed perturbation files (random seed 0) shared by all models. Embedding shuffle is described in Supplementary Note 1.

The DNA contribution of a perturbation is the score (accuracy or macro-F1) with intact inputs minus the score with perturbed DNA on the same examples; it is positive when the perturbation lowers the score. The DNA follow rate is computed over the examples that the model answers correctly with intact inputs, and is the percentage of these examples whose answer under DNA swap equals the label of the donor. Because the donor always has a different label, a followed swap is always an incorrect answer for the original example. For KEGG free-text answers, an answer counts as following the swap only if it names the donor’s disease and not the original one, so answers that list both diseases are not counted. These definitions are used throughout the paper.

### KEGG gene-masked training

To test whether removing the gene name changes DNA use, we retrained the 1.7B model on the released and held-out-question splits with the gene masked in both training and evaluation prompts, using two-part and three-part DNA inputs and a text-only control. In training targets we also masked the gene symbol, its description, the chromosome and any number of five or more digits (genomic positions); some protein aliases remained. Masking did not remove label information from the released split, because the pathway network string still identifies the disease: answering each masked evaluation question with the label of the training question with the same masked text scored 92.1%. On the held-out-question split, only 21% of masked evaluation questions had such a match, so this split is the informative test of masking. The gene-masked models were evaluated on the full DNA window and are therefore compared with the unmasked model evaluated on the full window (Supplementary Note 3).

### Released BioReason (Evo 2) checkpoints

We evaluated the released supervised fine-tuning (SFT) and reinforcement-learning (RL) checkpoints of Fesser et al. [25], which pair Qwen3-1.7B with a frozen Evo 2 1B encoder [2], through our pipeline with a compatibility layer. The evaluation set was the 145 held-out queries of the pathway-network split [22] (111 substitutions and 34 indels or multi-nucleotide variants), which cover 8 genes, 7 of which occur in the training rows of that split; majority-class accuracy is 41.4%. Swap donors were drawn from within these 145 queries (different label and gene), with the same seed-0 perturbations, greedy decoding and evaluation window as our KEGG models (Supplementary Note 4).

### Evidence-record variants

The DNA+evidence model was trained as the DNA-only model was. To measure how much its answers depend on the evidence record, we applied an evidence swap at test time, without retraining: for each variant of the 1,000-variant subset, the gene, chromosome and evidence record were replaced with those of the donor used in its DNA swap (a test variant from a different gene with the opposite label), while the variant’s own DNA was kept. The evidence swap is therefore the mirror image of the DNA swap, which keeps the text and replaces the DNA. The evidence follow rate is defined as the DNA follow rate is: among variants answered correctly with intact inputs, the percentage whose answer under the evidence swap equals the donor’s label.

A mismatched-evidence model (Supplementary Note 7) retained the evidence format but broke its link to the variant: at training and test, each variant’s DNA was paired with the gene, chromosome and evidence record of a randomly chosen variant of the same split from a different gene, assigned by a fixed random permutation. The donor’s label agreed with the variant’s label in 49.9% of rows. This model was also evaluated with the true evidence record on the 1,000-variant subset. The warm-start DNA+evidence model was initialized from the LoRA weights and projection of DNA-only replicate A and fine-tuned on the DNA+evidence prompt (Supplementary Note 7).

### Hint reliability

To measure how DNA use depends on a label hint of known reliability, we drew 10,000 training variants (50% pathogenic) from the ClinVar training set and 1,000 validation variants from the

ClinVar validation set, stratified by label (random seeds 0 and 100), and added to the DNA-only prompt the sentence “A prior curated assessment classified this variant as X.” Each training row received a uniform random number *u*, shared by all models. At hint reliability *r*, the hint appeared on every row and named the true label if *u < r* and the other label otherwise. Because the draws are shared, the models are nested: a hint correct at *r* = 0.75 is also correct at *r* = 0.85. Realized reliabilities were 0.495, 0.747, 0.847, 0.896, 0.948, 0.980, 0.990 and 1.0. A further model was trained without any hint. Each model was a 1.7B DNA-only model with a three-part DNA input, trained for 3 epochs. Three additional models, in which a correct hint was shown on only some training rows, are described in Supplementary Note 8.

Models were evaluated on the 1,000-variant test subset under five conditions: a hint generated by the training rule (for reliability models, correct with probability *r*); no hint; an always-wrong hint; DNA swap with the training-style hint; and sequence shuffle with that hint. The DNA contribution under swap is accuracy with the training-style hint minus accuracy with that hint and swapped DNA. The model that never saw a hint received no hint in the swap and shuffle conditions, so its DNA contribution is no-hint accuracy minus swap accuracy (Supplementary Note 8).

As a reference, XGBoost [24] was trained on the same 10,000 rows with frozen NT features (the mean variant-minus-reference embedding) and a hint feature (+1 for a pathogenic hint and *−*1 for a benign one). To match the removal of the hint from the LLM prompt, no-hint accuracy was scored by setting the hint feature of the already-trained model to missing (NaN) at test time, without retraining; XGBoost sends a missing value down a fixed default branch at each split. As with the LLM prompt without the hint, this input never occurred in training. Supplementary Note 8 reports three alternatives: the hint coded 0; the average of the logits of the predictions at hint = +1 and hint = *−*1 (the averaged prediction); and a model retrained with the hint missing on a random 20% of training rows.

### Reasoning models and trace corpus

For each ClinVar training variant, gpt-oss-120b [27] (high reasoning effort, temperature 1.0) wrote a reasoning trace ending with “Answer: {label}”. The teacher received no DNA sequence or embedding. Its user message contained the text of the student’s DNA+evidence prompt (gene, chromosome, evidence record and question, verbatim) and three additions that the student never sees: the true label; the edit type (“a single-nucleotide substitution”, without bases or position); and a line naming the AlphaGenome categories with a summary score of at least 0.9, or stating that there were none. The system message asked for 6 to 10 sentences of continuous prose that move from the motif and AlphaGenome findings (or their absence) to a molecular mechanism, its functional consequence and the gene’s disease relevance, and end with the label as the conclusion. It also instructed the teacher not to state a molecular consequence class, a database score absent from the prompt (allele frequency, constraint, SIFT, SpliceAI, ClinGen) or literal bases and positions; not to restate the label before the final line; not to name biosamples of categories below the 0.9 threshold; and not to refer to the instructions. Both messages are given verbatim in Supplementary Note 13. A trace was rejected if it lacked the trace delimiters or ended with an answer other than the label. It was also rejected if it broke one of the rules above (restating the answer before the final sentence, mentioning the supplied label or the instructions, citing evidence absent from the prompt or citing literal bases or positions) or dismissed the DNA evidence. After filtering, 46,168 traces remained (23,976 pathogenic and 22,192 benign), covering 92.4% of training variants. Student models (Qwen3-1.7B and Qwen3-4B, three-part DNA input, DNA+evidence prompt) were trained on targets of the form <think> trace </think> “Answer: {label}” for 5 epochs and evaluated at the final checkpoint. KEGG models were trained on the traces of the released BioReason dataset and likewise write a trace before answering. Reinforcement learning is described in Supplementary Note 10.

### Trace tests and claim audit

All trace tests were applied at test time to trained models, without retraining. To test whether the answer depends on the trace, we prefilled the assistant turn with <think> {trace} </think> “Answer:” and generated only the answer, either by forced choice over the label set or by free generation. In forced choice, the answer was the more probable of the first tokens of “benign” and “pathogenic” for ClinVar, and the training-set disease name with the highest log-likelihood after “Answer:” for KEGG; in free generation, up to 8 tokens were decoded greedily and parsed. Trace truncation kept the first 0, 25, 50, 75 or 100% of the model’s own greedy trace, measured in text tokens. Trace swap inserted the greedy trace of a donor example with a different answer while keeping the target’s own DNA and text; the donor was a variant with the opposite predicted label for ClinVar and an example with a different label and a correct answer for KEGG. A label-stripped swap deleted every sentence of the donor trace that named a label (ClinVar) or any candidate disease (KEGG), and a hard-stripped KEGG swap also deleted sentences with generic disease-class words. The trace follow rate is the percentage of answers equal to the label argued by the inserted trace, among examples answered correctly with the model’s own trace (all-row values in Supplementary Table S13).

For the KEGG claim audit, each trace was parsed with regular expressions for a stated genomic position, reference and alternate alleles, chromosome and variant type; these expressions were not validated against a hand-checked sample. The parsed statements were compared with the variant record, and each stated position was checked for verbatim occurrence in any training trace. Allele chance levels came from the empirical allele distribution. For ClinVar, the categorical and numerical claims in each trace were compared with the evidence record given to the model.

### Classical baselines

For ClinVar, logistic regression, XGBoost [24] (2,000 trees, depth 6, learning rate 0.05) and linear and RBF support vector machines were fitted to frozen NT embeddings. For the RBF kernel, *γ* was set to “scale” and *C* was chosen on validation using a 15,000-row training subsample before refitting on all training rows. Embeddings were pooled in three ways: as the mean variant-minus-reference embedding over the central 2,048-bp window used by the DNA-LLMs; as the mean over a local window of *±*20 NT tokens around the token with the largest variant-minus-reference change; and as the concatenation of the mean reference embedding, the mean variant embedding and the local mean. Each of the four classifiers was fitted to each pooling. Of these 12 models, we report the one with the highest validation macro-F1, the RBF support vector machine on the local pooling (validation 83.8%), which also had the highest test macro-F1; validation and test scores of all 12 are in Supplementary Table S10. A consequence-only baseline predicted, for each molecular consequence class, the majority label among the 49,988 training variants. Classes came from the most severe consequence in the ClinVar annotation of each variant (missense, synonymous, nonsense, splice site, intronic, UTR, other), and the 3,702 of 9,998 test variants without an annotation formed their own class. The evidence features were the flattened evidence record (one-hot motif categories, change in transcription-factor binding score and, for each AlphaGenome category, the summary score, number of tracks and top-three quantile scores), without gene, chromosome or biosample identities. XGBoost on NT plus evidence features used 3,000 trees, depth 6, learning rate 0.03 and early stopping on validation; NT plus AlphaGenome features, NT plus motif features and evidence features alone were fitted in the same way. For KEGG, XGBoost (400 trees, depth 4, learning rate 0.1) and logistic regression were fitted on text features (TF-IDF features of the pathway network string and gene symbols, plus a one-hot chromosome), on frozen NT embeddings, and on both.

### Statistics

The test used depends on the metric, and all comparisons are paired on the same examples. *Accuracy* (KEGG, the ClinVar hint and GRPO analyses, and the DNA and trace follow comparisons): exact McNemar’s test [37] on the discordant pairs. For ClinVar accuracy differences on the full test set, the Durkalski cluster-adjusted McNemar test [38], which treats genes as clusters, is also given (Supplementary Table S9). *Macro-F1* (ClinVar): McNemar’s test does not apply to macro-F1, which is not a mean of per-example scores. Differences in macro-F1, including DNA contributions, are reported with a percentile 95% CI from a gene-level bootstrap, in which genes were resampled with replacement together with all their variants [39] (*B* = 10,000), and tested with a gene-level sign-flip permutation test, in which a gene’s predictions from the two conditions were exchanged together for all its variants (10,000 random flips; smallest attainable *P* about 10*^−^*^4^). Clustering by gene accounts for the correlation of variants within a gene. Where a ClinVar DNA contribution is printed with a *P* value only, the value is from McNemar’s test on accuracy for the same pair of conditions and is labeled as such. *Proportions* (follow rates, accuracy of a single model): Wilson 95% intervals [40]. *Distributions* of predicted probabilities between two models on the same variants: two-sided Wilcoxon signed-rank test, with the median paired difference and a 95% CI based on 2,000 gene-level bootstrap resamples. For every macro-F1 comparison in the main text, Supplementary Table S9 also gives the variant-level McNemar’s *P* on accuracy. Differences pooled over training runs, reported only in Supplementary Note 5, are the mean of the per-run differences, with the same gene resample used for every run. For KEGG comparisons with no detectable DNA effect, equivalence was assessed with two one-sided tests (TOST) [41, 42] on the paired accuracy difference *d*, using a Wald 90% CI with standard error 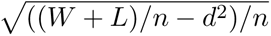, where *W* and *L* are the discordant counts. The margins were set after the KEGG results were available. The primary margin of *±*5 pp is about one-eighth of the smallest accuracy drop caused by gene-name masking on KEGG (37.3 pp) and close to the 5.2 pp of headroom that the gene lookup leaves on the released split; a stricter margin of *±*3 pp served as a sensitivity analysis. Holm correction [43] was applied across the 18 KEGG DNA comparisons (gene-name masking excluded); *P* values outside this family are unadjusted, and values between 0.01 and 0.05 should be read as nominal. Apart from the one-sided tests that make up TOST, all tests are two-sided. Comparisons of DNA use between separately trained models, such as the DNA follow rates of the DNA-only and DNA+evidence models, are descriptive and were not tested, because the two rates are computed on different sets of correctly answered variants.

## Author contributions

Li Shen conceived the study and mentored Adarsh Ramamurthy throughout the project. Adarsh Ramamurthy implemented all experiments. Both authors analyzed the data and interpreted the results. Adarsh Ramamurthy drafted the manuscript, and Li Shen helped edit it.

## Acknowledgments

This work was supported in part through the Minerva computational and data resources and staff expertise provided by Scientific Computing and Data at the Icahn School of Medicine at Mount Sinai and supported by the Clinical and Translational Science Awards (CTSA) grant UL1TR004419 from the National Center for Advancing Translational Sciences.

## Code and data availability

The study repository contains the training and evaluation code, the KEGG and ClinVar split assignments, and the data and scripts used to generate the figures. It also provides instructions for obtaining the source datasets. The repository is hosted at https://github.com/shenlab-sinai/bioreason-dna-dependence, and the version used in this study is release v1.0 (https://github.com/shenlab-sinai/bioreason-dna-dependence/releases/tag/v1.0).

