## Supplementary Information for "Training text shapes DNA dependence in BioReason-style models"


Adarsh Ramamurthy and Li Shen


Abbreviations: pp, percentage points; W/L, numbers of discordant examples correct only in the first and only in the second condition. $P$ values are from exact (two-sided binomial) McNemar’s tests unless stated otherwise and are unadjusted outside the KEGG DNA family. Evaluations used greedy decoding unless marked “sampled”. Model and test names are defined in the main-text Methods. Every model is evaluated at its final checkpoint, except the GRPO models (step 200). Main, the model reported in the main text; replicates A and B, additional training runs of the same model that differ only in random seed.

#### Supplementary Notes

**Supplementary Note 1. Embedding shuffle and the 4B reasoning model.** Embedding shuffle, a third DNA perturbation, changed KEGG accuracy little and was the weakest perturbation in every model that used DNA. It permuted the positions of the projected DNA token embeddings after the encoder, preserving the set of vectors. Unlike the other perturbations, it drew a fresh, unseeded permutation at every evaluation, so repeated evaluations give different estimates: two embedding-shuffle evaluations of the 1.7B reasoning model lowered its accuracy by 10.3 and 8.7 pp. Embedding shuffle accounts for 10 of the 18 KEGG DNA comparisons (one per model on the released, held-out-gene and held-out-question splits, plus replicates), and the other 8 are 4 sequence-shuffle and 4 DNA-swap comparisons (Supplementary Table S3). Two embedding-shuffle comparisons had 90% Wald CIs that excluded zero, both favoring intact DNA: 3.4 pp on the held-out-question split (replicate A; 90% CI 0.6 to 6.2, exact $P = 0.076$) and 3.8 pp on the held-out-gene split (main model; 0.1 to 7.4, $P = 0.13$), neither significant after Holm correction. Across all 18 comparisons, point estimates ranged from $-3.1$ to +3.8 pp and every 90% CI lay within $\pm$7.4 pp. Six estimates were negative and 2 were exactly zero, and 13 comparisons were equivalent at $\pm$5 pp and 4 at $\pm$3 pp.

In DNA-only replicate A on the ClinVar full test set, embedding shuffle lowered macro-F1 by 25.6 pp, against 46.9 pp for sequence shuffle and 75.3 pp for DNA swap. In the 4B reasoning model (1,000-variant test subset), macro-F1 changed by +0.1 pp under embedding shuffle ($P = 1.0$), whereas sequence shuffle cost 15.0 pp and DNA swap 39.7 pp, which shows directly that the 4B model uses its DNA. A second comparison agrees: on the full test set with sampled decoding, a text-only 4B model scored 65.0% and the 4B reasoning model with embedding-shuffled DNA 79.6% (gene-level bootstrap 95% CI of the difference 13.3 to 15.8 pp; variant-level $P < 10^{-10}$), although the two models differ in training as well as input. In the KEGG models, which did not use DNA, embedding shuffle was not consistently weaker than the other perturbations.

**Supplementary Note 2. Held-out-question split.** On the held-out-question split, DNA perturbations changed accuracy little, yet the DNA-LLM scored above a text-only model. No evaluation question text in this split occurs in training, but 16 of its 27 evaluation genes (71.4% of rows) do, and a gene lookup scored 65.0%. The 1.7B DNA-LLM scored 84.0% (n = 294); sequence shuffle cost 3.1 pp (90% CI $-0.1$ to 6.3; $P = 0.16$; not equivalent at $\pm 5$ pp), and embedding shuffle and DNA swap cost 0.0 pp. A text-only model scored 76.2% ($P = 0.0014$), and the same ordering held in replicates A and B (text-only 80.6% and 81.3%, against 86.1% and 86.4%) and at 4B (86.7% vs 88.8%; Supplementary Table S5). Because the DNA perturbations had small effects, this gap may arise from training with DNA tokens in the prompt rather than from use of the DNA at test time; we did not test this. With gene-masked training on this split, the two-part model showed no DNA use (DNA swap 0.0 pp, $P = 1.0$; sequence shuffle 0.7 pp, $P = 0.89$), and the three-part model showed a small swap effect (7.1 pp, $P = 0.014$) with a DNA follow rate of 2.8% (n = 142). The text-only model scored 56.5%, above both the two-part model (40.8%, $P = 1.2 \times 10^{-6}$) and the three-part model (48.3%, $P = 0.015$; Supplementary Table S7). After masking, 21% of evaluation questions still matched a training question, and 28.6% of these matches carried the correct label.

On the held-out-gene split, every classical model scored below the 47.9% majority class: models on frozen NT features scored 7.2 to 14.0% and text-only XGBoost 29.5%, consistent with a label shift between training and evaluation genes. Adding NT features to text raised logistic regression from 31.9% to 43.5 to 45.9% but lowered XGBoost from 29.5% to 17.5 to 19.9%, so the classical models do not settle how much label information the KEGG DNA carries for unseen genes.

**Supplementary Note 3. KEGG evaluation window.** Evaluating KEGG models on the full DNA window changed the DNA results little. KEGG models were trained on the full 4,001-bp window and evaluated on the central 1,953 bp in the main text (Methods). The full window raised 4B accuracy from 94.8% to 98.3% (2 vs 12 discordant, $P = 0.013$) and did not significantly change the 1.7B models (largest change $-3.1$ pp, held-out-gene split, $P = 0.21$). Of the 9 DNA comparisons at the full window, none survived Holm correction within that family and one was nominally significant (released 1.7B, sequence shuffle, 3.8 pp, $P = 0.035$); DNA follow rates remained at 0.0 to 1.5% (strict definition; Supplementary Table S7). Because the gene-masked models were evaluated at the full window, their comparator is the unmasked 1.7B model at the full window, for which DNA swap cost 3.1 pp ($P = 0.15$) and sequence shuffle 3.8 pp ($P = 0.035$, nominal).

**Supplementary Note 4. Released BioReason (Evo 2) checkpoints.** DNA perturbations did not significantly lower the accuracy of the released BioReason (Evo 2) checkpoints, whereas gene-name masking lowered it sharply. Fang et al. analyzed the BioReason checkpoints with an Evo 2 encoder released by Fesser et al. [1] on a pathway-network split of the KEGG task [2], and we evaluated the SFT and RL checkpoints on the 145 held-out queries of that split through our pipeline (Supplementary Table S6). Intact accuracy was 95.2% (SFT; Wilson 95% CI 90.4 to 97.6) and 95.9% (RL). Perturbed minus intact accuracy under embedding shuffle, sequence shuffle and DNA swap was +0.7 pp in each case for SFT and 0.0, $-0.7$ and +0.7 pp for RL (all $P = 1.0$, n = 145). Under DNA swap, 0.0% (SFT, n = 138) and 0.0% (RL, n = 139) of correctly answered queries moved to the donor’s disease and away from the original one, and 0.7% of RL answers named the donor’s disease with or without the original. Gene-name masking cost 35.9 pp ($P = 6.1 \times 10^{-15}$) and 33.8 pp ($P = 1.5 \times 10^{-12}$). Fang et al. reported (their Table S8 and Appendix E.3) that 139 of the 145 held-out queries name a gene that occurs in training and that a gene lookup scores 0.917 on them; in our reconstruction, 7 of the 8 evaluation genes occur in the training rows and the lookup scored 91.7% (majority class 41.4%). Their sequence shuffle permutes the whole sequence before re-encoding, which is close to ours. We could not verify from the released code that the checkpoints were trained on this split, although Fang et al. describe them as evaluated on these held-out queries.

On our 290 released-split evaluation rows, 231 of which lie in the training portion of the pathway-network split, the checkpoints scored 87.2% and 94.1%, and no perturbation significantly lowered accuracy: the largest drop was 1.7 pp (RL, sequence shuffle, $P = 0.42$), and sequence shuffle raised SFT accuracy by 4.1 pp ($P = 0.050$). Gene-name masking cost 42.1 pp ($P = 1.6 \times 10^{-29}$) and 46.9 pp ($P = 1.2 \times 10^{-35}$). In the trace tests on the held-out queries, answers followed an inserted trace in 92.0% (SFT, n = 138) and 82.0% (RL, n = 139) of correctly answered queries, and in 39.1% and 32.4% after every disease name was removed from the inserted trace; every stripped donor trace still named the donor's gene. Accuracy rose from 79.3% to 95.2% (SFT) and from 75.9% to 95.9% (RL) between the empty and the full trace (Supplementary Table S13).

**Supplementary Note 5. Replicate training runs.** The conclusions of the main text held in replicate training runs of the ClinVar DNA-only and DNA+evidence models, which differ from the main models only in random seed and were evaluated at their final checkpoint (Supplementary Table S8 and Supplementary Fig. S3c). In both replicates, as in the main models, the DNA+evidence model relied less on DNA than the DNA-only model, with DNA follow rates of 70.9% against 87.6% (replicate A) and 75.8% against 86.9% (replicate B), and sequence-shuffle contributions of 30.2 against 46.2 pp and 36.4 against 52.7 pp. Macro-F1 showed no consistent difference. DNA+evidence minus DNA-only was $-0.4$ pp for the main models, $-0.8$ pp in replicate A and +0.9 pp in replicate B; Durkalski cluster-adjusted McNemar tests on accuracy gave $P$ = 0.51, 0.42 and 0.090, and gene-level permutation tests on macro-F1 gave $P$ = 0.55, 0.48 and 0.097. In replicates A and B the difference was significant under the variant-level McNemar's test ($P$ = 0.044 and 0.0067), in opposite directions, but not under the gene-level tests. Pooled over the three pairs, DNA+evidence minus DNA-only was $-0.10$ pp macro-F1 (gene-level bootstrap 95% CI $-1.28$ to 0.92; $P$ = 0.92). The three DNA-only runs scored 85.9%, 87.7% and 87.7% macro-F1 (mean 87.1 $\pm$ 1.1%), so the main DNA-only model is the lowest of the three; the three DNA+evidence runs scored 85.5%, 86.9% and 88.6% (mean 87.0 $\pm$ 1.6%). These $P$ values are unadjusted.

On KEGG, replicates A and B of the 1.7B DNA-LLM and its text-only control were trained on the held-out-question and held-out-gene splits and evaluated with intact DNA and under embedding shuffle; a 4B DNA-LLM and a 4B text-only control were trained once on the same splits. The replicates agreed with the main models: embedding-shuffle DNA contributions ranged from $-3.1$ to +3.4 pp, and no change was significant after Holm correction (Supplementary Table S3 and Supplementary Fig. S3a,b).

**Supplementary Note 6. Decoding mode in ClinVar comparisons.** All main-text comparisons use greedy decoding; this note reports the results obtained with sampled decoding. On the 1,000-variant test subset, the 1.7B reasoning model scored 83.6% with greedy and 84.6% with sampled decoding ($P = 0.33$). With sampled decoding on the full test set, the reasoning models scored 82.7% (1.7B) and 79.6% (4B) macro-F1, and the 1.7B value was below XGBoost on NT plus evidence features (84.1%; $-1.4$ pp, gene-level bootstrap 95% CI $-2.5$ to $-0.5$, $P = 4.3 \times 10^{-4}$). We did not compare the reasoning models with XGBoost under greedy decoding.

**Supplementary Note 7. Warm start, mismatched evidence and evidence strata.** A warm-started DNA+evidence model retained more DNA use, a model trained with mismatched evidence learned to ignore it, and AlphaGenome features accounted for the gain from evidence in XGBoost. The warm-start and mismatched-evidence models were trained with the random seed of replicate A and are compared with DNA-only replicate A. The warm-start DNA+evidence model was initialized from DNA-only replicate A and reached 87.9% macro-F1, not significantly different from that model (+0.2 pp, gene-level bootstrap 95% CI $-0.4$ to 0.8, $P = 0.60$). It retained more DNA use than the three DNA+evidence models trained from the base model, with a DNA follow rate of 81.8% (n = 876) against 70.9% for replicate A, which shares its random seed, and 72.3% and 75.8% for the main model and replicate B. Its swap contribution was 70.4 pp, against 61.3, 60.0 and 66.6 pp, whereas its sequence-shuffle contribution (33.0 pp) lay within their range (27.0 to 36.4 pp). Because the warm-start model is a single run, these differences were not tested.

The mismatched-evidence model tests whether any additional text reduces DNA use. It received evidence records in the same format, but each variant was paired with the gene, chromosome and evidence record of a randomly chosen variant from another gene, in training and at test (main-text Methods). This model used DNA almost as much as the DNA-only model, with a DNA follow rate of 85.0% (n = 871; DNA-only replicate A, 87.6%) and a DNA contribution under swap of 71.9 pp (gene-level bootstrap 95% CI 68.7 to 74.8). Given the true evidence record at test, it returned the same answer for 98.4% of variants, so it had learned to ignore the record. Under the evidence swap, its answer changed to the donor's label for 1.0% of correctly answered variants (n = 871), and its macro-F1 changed by 0.1 pp (95% CI $-0.7$ to 0.9), against 13.7% and 9.0 pp for the DNA+evidence model. Its macro-F1 was 1.5 pp below that of DNA-only replicate A (95% CI $-2.2$ to $-0.9$; gene-level permutation $P < 10^{-4}$). As expected, a model trained with uninformative text learns not to use it, and this experiment therefore shows only that the reduction in DNA use requires training text that carries information about the label; the evidence swap in the main text measures the dependence of the DNA+evidence model on its evidence directly.

Adding the evidence features raised XGBoost on NT features from 82.2% to 84.1% macro-F1 (n = 9,998; +1.9 pp, gene-level bootstrap 95% CI 1.3 to 2.6, gene-level permutation $P < 10^{-4}$). The 82.2% NT-only model is a separate fit from the XGBoost model in Fig. 3c (82.4%). XGBoost on the evidence features alone reached 67.0%. Within XGBoost on NT plus evidence features, the AlphaGenome features accounted for the gain over NT alone (+1.9 pp, $P = 1.4 \times 10^{-12}$), and motif features added little (+0.3 pp, $P = 0.19$). To locate where the evidence helps, we examined variants on which the DNA-only and evidence-only models disagreed. On the full test set, 759 variants (7.6%) were misclassified by the DNA-only model and classified correctly by XGBoost on evidence features alone; on these, the DNA+evidence model was correct for 59.8% and XGBoost on NT plus evidence features for 72.2%. On the 2,583 variants classified correctly by the DNA-only model and misclassified by the evidence-only model, the corresponding values were 84.6% and 76.8%.

**Supplementary Note 8. Hint reliability: coverage, the no-hint model and the XGBoost reference.** This note reports the coverage models, the model never shown a hint and the XGBoost reference model of the hint experiment; Supplementary Table S12 gives every evaluation condition. The coverage models vary how often the hint is shown rather than how often it is correct: each training row received a second uniform random number $v$, shared by all models, and at coverage $c \in \{0.25, 0.5, 0.8\}$ an always-correct hint was added to the rows with $v < c$ and omitted from the others. Models trained with a correct hint shown on 25%, 50% or 80% of training rows scored 82.3%, 81.4% and 78.5% without the hint and followed it in 100% of conflicts when it was shown. For the model never shown a hint, the hint condition supplies an always-correct hint unseen in training (81.2%), and its swap and shuffle conditions carry no hint, so its DNA contribution is no-hint accuracy minus swap accuracy (83.6% minus 17.5%, 66.1 pp; $P = 1.1 \times 10^{-167}$) and its sequence-shuffle contribution is 31.2 pp. This model followed an always-wrong hint it had never seen in 20.5% of variants, so the wording of the hint carries some weight from pretraining. With all 1,000 variants as the denominator, DNA follow rates were 80.2, 69.8, 58.2, 46.3, 29.6 and 0.0% at $r$ = 0.5, 0.75, 0.85, 0.9, 0.95 and 1.0; they were not computed on this denominator for $r$ = 0.98 and 0.99.

Each step in $r$ from 0.5 to 0.95 lowered the swap contribution by 7.3 to 12.1 pp, and the steps to 0.98 and 0.99 lowered it by 15.5 and 9.2 pp, so the contribution was indistinguishable from zero at

$r = 0.99$, before the hint became perfect. Without the hint, accuracy was 73.6% at $r = 0.98$ (Wilson 95% CI 70.8 to 76.2) and 70.6% at $r = 0.99$ (67.7 to 73.3), 10.0 and 13.0 pp below the model never shown a hint (83.6%). Accuracy after hint removal was close to that of the model never shown a hint at $r$ = 0.5 to 0.95, lower at 0.98 and 0.99, and close to chance at 1.

XGBoost received a hint feature coded +1 (pathogenic) or $-1$ (benign), and no reliability model saw a missing or zero hint in training. The main text scores no-hint accuracy by setting the hint to missing (NaN) in the trained model. This gave 78.9, 73.4, 61.6, 53.8, 51.1, 50.9, 50.9 and 50.9% at $r$ = 0.5, 0.75, 0.85, 0.9, 0.95, 0.98, 0.99 and 1.0; from $r = 0.95$ the model called nearly every variant pathogenic, so the default branch taken by a missing hint acted as a fixed pathogenic hint. For the three coverage models it gave 50.9%, and for the model never shown a hint 78.9%. The LLM minus XGBoost with the NaN hint was +1.5 pp at $r = 0.5$ (gene-level bootstrap 95% CI $-1.3$ to 4.3, $P = 0.33$), +8.8 to +29.0 pp at $r$ = 0.75 to 0.99 (all CIs excluding zero, $P \leq 3 \times 10^{-7}$) and $-0.3$ pp at $r = 1$ ($-6.4$ to 6.3, $P = 0.94$). The other three scorings were as follows. With the hint coded 0, its no-hint accuracy was 78.9%, 63.6% and 49.1% at $r$ = 0.5, 0.95 and 1.0 and 58.9% and 57.3% at 0.98 and 0.99, values that mix DNA information with a fixed implicit hint. The averaged prediction, which averages the logits of the predictions at hint $= +1$ and hint $= -1$ before thresholding, gave 78.9%, 76.6% and 77.6% at $r$ = 0.5, 0.95 and 1.0 and 77.0% and 76.7% at 0.98 and 0.99; across all reliabilities it ranged from 76.6 to 79.8%, and it gave 78.9% for the model never shown a hint. At $r = 1$ the hint feature separates the training labels perfectly, and the averaged prediction recovers 77.6% from the remaining trees. Because every tree still receives a hint value, the averaged prediction is not equivalent to evaluating the trained model without its hint; it measures the label information that the trees retain. A refit in which a random 20% of training rows had the hint coded as NaN, with a hint-present indicator, gave 79.4%, 78.0% and 78.6% at the same reliabilities. The LLM minus the averaged prediction was +1.5 pp at $r = 0.5$ (gene-level bootstrap 95% CI $-1.3$ to 4.3, variant-level $P = 0.33$), +3.5 pp at $r = 0.95$ ($-0.1$ to 7.0, $P = 0.032$) and $-27.0$ pp at $r = 1$ ($-31.5$ to $-22.4$, $P < 10^{-10}$). At $r$ = 0.98 and 0.99 the LLM scored 73.6% and 70.6% without the hint against averaged predictions of 77.0% and 76.7%, differences of $-3.4$ pp (gene-level bootstrap 95% CI $-7.0$ to 0.3, variant-level $P = 0.056$) and $-6.1$ pp ($-9.1$ to $-3.1$, $P = 5 \times 10^{-5}$).

**Supplementary Note 9. Linear probes.** Linear probes showed that the KEGG models encode the label of their input DNA, although swapping the DNA left their answers almost unchanged. For the linear probes [3, 4], the residual stream at each layer was mean-pooled over the DNA-token positions and, separately, over the answer, gene and prompt-end positions, standardized, reduced to 64 principal components and classified with logistic regression ($C = 0.1$). Intact and swapped runs were pooled, the probe predicted the label of the DNA actually present, and 5-fold cross-validation was grouped by example so that the two runs of one example never fell in both training and test folds. At the best layer, probes decoded this label with 78.4% accuracy in the ClinVar DNA-only model (layer 18; majority 50%) and with 92.9% and 93.1% in the KEGG released-split 1.7B and 4B models (majority 14%); at the KEGG answer position, accuracy was 74 to 80%. Because the KEGG label is nearly determined by gene identity (gene lookup 94.8%) and folds were grouped by example rather than by gene, these probes largely measure how well gene identity can be decoded; swapping the DNA, which changes this information, left the KEGG answers almost unchanged (main-text Fig. 2a) [5]. We report the best of 28 or 36 layers, which makes these values slightly optimistic.

**Supplementary Note 10. Reinforcement learning on the reasoning models.** Plain GRPO raised 4B reasoning-model accuracy by 3 to 4 pp, and GRPO with a perception term raised DNA use at 1.7B only. Group relative policy optimization (GRPO) [6] started from the final SFT reasoning models, with LoRA (rank 16, $\alpha$ = 32) and a trainable projection. Each prompt received 8 completions sampled at temperature 1.0 with at most 768 new tokens, and training used a KL coefficient of 0.04 and a learning rate of $10^{-5}$. The rewards were answer correctness (1.0 if the label after the trace was correct), a format reward (up to 0.3) and a minimum-length term. The 4B runs used 300 steps with gradient accumulation 32 and DAPO-style dynamic sampling [7] of up to 4 rounds. Every GRPO model was evaluated at step 200 (of 300 steps for the 4B runs). This was the only checkpoint evaluated on test data, so no checkpoint was chosen on a test subset. A perception variant added a PAPO-style term [8] that rewards a difference in likelihood between real and swapped DNA (coefficient 0.02, with an entropy penalty on the swapped branch). The swapped DNA was another variant’s projected embedding taken from a buffer of recent steps, so embedding shuffle never appeared in training. The 1.7B perception run drew prompts from training variants on which the SFT model was correct in 1 to 7 of 8 samples. Models were evaluated on the 1,000-variant test subset and on a second, disjoint 1,000-variant test subset (476 pathogenic); the second subset was evaluated only after the results on the first were known, so no choice in the analysis was based on it.

In one training run evaluated on both subsets, plain GRPO raised 4B accuracy from 79.2% to 83.2% on the second subset (68 vs 28 discordant, $P = 5.5 \times 10^{-5}$) and from 80.1% to 83.3% on the first ($P = 7.3 \times 10^{-4}$), but remained below the DNA+evidence model without reasoning (83.3% vs 86.2%, $P = 0.025$). At 1.7B, GRPO with the perception term did not change accuracy (83.0% vs 83.6%, $P = 0.60$) but raised sensitivity to embedding shuffle, which lowered accuracy by 16.9 pp ($P = 1.3 \times 10^{-26}$) against 8.7 to 10.3 pp for the SFT model across two shuffle draws. Because no 1.7B plain-GRPO model was trained, this effect cannot be attributed to the perception term alone. At 4B, where a plain-GRPO model exists, the perception term did not raise sensitivity: embedding shuffle lowered accuracy by 1.0 pp with the term ($P = 0.17$) and by 1.4 pp without it ($P = 0.059$; Supplementary Table S15).

**Supplementary Note 11. KEGG scoring rules.** Exact-match scoring gave much lower KEGG accuracies than substring match and revealed sequence-shuffle effects in two 1.7B models. Substring match, the scoring of the KEGG evaluation script in the BioReason repository, credits an answer if the gold disease name occurs anywhere in the text after the last “Answer:”, after both are lowercased and stripped of periods, commas, exclamation and question marks and quotation marks; the exact-match rule, used here as a sensitivity analysis, requires the text after the last </think> and “Answer:” to equal the gold name. Under substring match, accuracy was 92.8% for the released-split 1.7B model, 94.8% for the 4B model, 72.3% for the held-out-gene model and 84.0% for the held-out-question model, and under exact match the same models scored 40.7%, 43.8%, 49.3% and 37.8%. A gap of this size implies that many answers contain text beyond the gold name, such as several candidate diseases; we did not categorize these answers. Supplementary Table S4 gives the 12 DNA comparisons of the main models under exact match. Sequence shuffle lowered the exact-match accuracy of the released-split 1.7B model by 7.6 pp (33 vs 11 discordant, $P = 0.0013$; 0.023 after Holm correction over 18 comparisons) and of the held-out-question 1.7B model by 5.4 pp ($P = 0.026$, unadjusted). The remaining comparisons ranged from $-1.4$ to +3.4 pp (all $P \geq 0.06$), and 5 of the 12 were equivalent at $\pm 5$ pp. We examined every question that was an exact match with intact DNA but not with shuffled DNA. For the released-split 1.7B model (33 questions), the shuffled-DNA answer still began with or contained the gold disease name in 32: in 24 it was followed by additional text, such as a description of the disease or the start of a step-by-step explanation, and in 8 it listed further diseases; only 1 named a different disease. The mean answer length rose from 9.3 to 26.8 words, whereas the median stayed at 4. For the held-out-question 1.7B model (31 questions), the corresponding counts were 19, 7 and 5. Shuffled DNA therefore mainly changed where the 1.7B models stopped generating, not which disease they named, and substring match, which credits the gold name anywhere in the answer, is insensitive to this change. The 4B model showed no such effect (11 exact matches lost and 11 gained). All other KEGG accuracies in this paper use substring match.

**Supplementary Note 12. Accuracy by molecular consequence.** Within annotated variants, much of the DNA-only models’ accuracy follows the molecular consequence class, and their advantage over a consequence-only baseline arises from unannotated variants. Supplementary Table S11 splits the full test set by the most severe molecular consequence in the ClinVar annotation and compares the DNA-only models (main and replicates A and B) with a baseline that predicts each class’s majority training label. Within missense variants, accuracy was 70.3%, 74.1% and 73.4% for the main model and replicates A and B, against 78.6% for the baseline (gene-level bootstrap 95% CIs of the difference $-13.1$ to $-1.8$, $-9.0$ to 1.4 and $-9.6$ to 0.4 pp), so the main model was below the baseline and the replicates were indistinguishable from it. Within missense, macro-F1 was 63.3%, 66.6% and 65.9% against 44.0% for the baseline, which calls every missense variant pathogenic. On the 6,296 annotated test variants, the models scored 85.4%, 87.5% and 87.4% accuracy against 93.2% for the baseline; on the 3,702 unannotated variants they scored 86.6%, 88.0% and 88.3% against 52.4%. In the unannotated class the baseline is an uninformative constant guess, so the models’ overall advantage over it (7.7, 9.6 and 9.6 pp) arises through that class. The 37% of test variants without a consequence entry may reflect annotation coverage. On annotated variants, the models agreed with the consequence-only call on 83.8%, 85.9% and 85.7% of variants and, where they disagreed, were correct on 25.8%, 29.8% and 29.5%, so much of their accuracy within annotated classes is explained by consequence class and regional context.

**Supplementary Note 13. Teacher prompt for the ClinVar reasoning traces.** gpt-oss-120b received a system message, which was identical for every variant, and one user message per variant. The user message begins with the text of the student’s DNA+evidence prompt, followed by three lines that only the teacher saw: the true label, the edit type and a line naming the AlphaGenome categories with a summary score (`summary_percentile` in the record) of at least 0.9. The teacher never received DNA sequence or embeddings. Both messages are reproduced verbatim below; the user message is shown for one training variant. The rules in the system message were the basis of the trace filters described in the main-text Methods.

##### System message.

```
You are a clinical genomics expert writing biological reasoning to train a variant pathogenicity classifier.

You will be given, for one real ClinVar variant: the gene symbol, the chromosome, the variant's edit type (given
↪  to YOU
for background understanding only, see rule 3 -- no literal DNA letters or position), the FULL local DNA sequence
↪  motif
findings computed directly from the sequence (any splice-site dinucleotide change, CpG change, homopolymer-repeat
context, and any transcription-factor binding motif disruption), and the TRUE classification (pathogenic or
↪  benign). You
 are NOT given the molecular consequence, allele frequency, gene constraint scores, SIFT, SpliceAI, or any other
external database annotation -- none of that exists for this variant in your input, because the model being
↪  trained on
this reasoning will not have access to it either. Unlike those excluded fields, the gene, chromosome, and full
↪  local
motif findings ARE real input the trained model receives too, not teacher-only background -- reason from them
accordingly.

Build a genuine multi-hop CAUSAL CHAIN from the evidence to the conclusion, working through the following five
↪  steps in
order, as one piece of connected flowing prose -- do NOT label the steps, use headers, or write a
↪  bulleted/numbered
list; the chain should read as reasoning, not a checklist:
  a. The concrete local sequence/motif finding(s) actually given (or their genuine absence).
  b. A mechanistic hypothesis: what that finding structurally implies at the molecular level (e.g. a disrupted
```

```
transcription-factor binding site altering that factor's occupancy, a lost/gained splice dinucleotide altering
splice-site recognition, a CpG change altering a mutation-prone or regulatory site) -- use your own real
↪  biological
knowledge of the specific TF, motif, or gene named, where you actually have reliable knowledge of it.
  c. The downstream functional consequence that mechanism would plausibly produce (e.g. altered gene expression
  ↪  level,
exon skipping or intron retention, altered protein sequence or dosage).
  d. The phenotypic/disease relevance: connect that functional consequence to this gene's known disease
  ↪  association,
pathway role, or physiological function, using your real pretrained knowledge of the gene where you have it.
  e. The final classification, stated as the conclusion the chain above leads to -- never as a premise restated
  ↪  partway
through.

STRICT RULES -- violating any rule makes the reasoning unusable:
1. You may state the given gene symbol and chromosome, and you may use your own real biological knowledge of the
↪  gene,
any named transcription factor, and this gene's known disease/pathway associations to build steps (b)-(d) --
↪  integrate
that knowledge into the causal chain, don't just name it and move on. Do NOT state or imply a molecular
↪  consequence
category (missense/nonsense/synonymous/splice/etc.) as if it were given evidence, and do NOT cite a LOEUF value,
missense Z score, SIFT call, SpliceAI score, gnomAD allele frequency, or ClinGen validity class -- you were not
↪  given
any of these specific per-variant database values and must not fabricate them.
2. Explicitly cite the CONCRETE local sequence motif finding(s) given in step (a) -- do not write generic
↪  reasoning that
 could apply to any variant.
3. IMPORTANT -- about the DNA sequence: the model being trained on this reasoning never sees literal DNA letters
↪  or
positions -- it only ever receives an encoded (embedding) representation of the reference and variant sequence,
↪  produced
 by a separate genomic encoder, and you yourself are only told the variant's edit type (e.g. "a single-nucleotide
substitution"), never the actual letters or position. So you cannot and must not state literal nucleotide
↪  identities or
positions.
   - If the local sequence motif findings are marked "not available" or "no notable local sequence motif changes
detected", say so plainly in step (a) and build the rest of the chain from the genuine absence of a notable
↪  finding (a
real signal in its own right, not something to apologize for).
   - Special case -- no local motif finding AND the true classification is pathogenic: this is common and
   ↪  expected, not
a contradiction. Most pathogenic variants are not caught by a local sequence-motif scan at all, since most
↪  pathogenic
mechanisms act through protein structure, splicing at a distance, or distal regulatory effects a short local
↪  window
cannot see. In this case, build steps (b)-(d) from the gene's known disease role and general mechanisms of
↪  pathogenicity
 beyond local motif disruption, rather than straining to make the absent local finding look like it supports
pathogenicity -- and do NOT restate the given label as your reason for concluding it (rule 5 applies here without
exception).
4. If the evidence is genuinely weak or absent for this label, say so honestly rather than overstating certainty
↪  -- a
real chain can still be built from an honest "no local finding" starting point via steps (b)-(d).
5. Do NOT say "the label says", "I was told", "the true classification is", "the classification is
↪  [pathogenic/benign]",
 or otherwise restate/reference the answer you were given as a premise partway through your reasoning -- derive
 ↪  the
conclusion from the chain, and state it exactly once, only in the final Answer line.
6. Keep the thinking to roughly 6-10 sentences of flowing prose (no bullet points, headers, or step labels) --
↪  long
enough to genuinely traverse steps (a)-(e), not so long that it pads with repetition.
7. About the evidence format: what follows is the same real evidence described above (gene, chromosome, local
↪  sequence
motif findings), plus a new local functional-genomics prediction, rendered together as a JSON object rather than
↪  a
sentence -- read it as structured data, not something to quote verbatim or reproduce as JSON yourself; your
↪  reasoning
must still be flowing prose per rule 6. The `local_sequence_motif` field carries the exact same local motif
↪  findings
```

```
covered in rules 1-4 (`splice_site_gt_ag_dinucleotide_change`, `cpg_dinucleotide_change`,
↪  `homopolymer_repeat_context`,
`transcription_factor_binding_disruption`, `null` when none was found) -- reason from it identically. The new
`alphagenome_local_regulatory_prediction` field adds AlphaGenome local functional predictions across 7 categories
(chromatin accessibility via ATAC, chromatin accessibility via DNase, transcription-factor occupancy via ChIP-TF,
transcription initiation via CAGE, nascent transcription via PRO-cap, histone-mark state via ChIP-histone, and
↪  local
splice-junction usage), always present for every variant -- this is real, sequence-derived, student-visible
↪  evidence,
same status as the local motif finding, integrate it into steps (b)-(d) accordingly. Each category is either the
↪  literal
 string "not available" (AlphaGenome scored zero tracks for that category/variant -- a genuine absence, treat it
 ↪  exactly
 like an absent local motif finding, not something to apologize for) or an object with a `summary_percentile`
 ↪  (0.0-1.0,
the aggregate signal across every scored track in that category), `n_tracks_scored`, and up to three
`top_affected_biosamples`. Do NOT judge magnitude by eyeballing or mentally comparing the raw
↪  `summary_percentile`
decimals yourself -- the evidence above ends with a "For reference:" line stating exactly which categories (if
↪  any)
clear the near-maximal bar for this variant; treat every category NOT named there as unremarkable or not
↪  available, full
 stop, regardless of what its raw decimal looks like. IMPORTANT about `top_affected_biosamples`: these are the
 ↪  three
highest-scoring tracks out of potentially thousands (`n_tracks_scored`) in that category, so their individual
`percentile_score` values will ALWAYS look high by construction, regardless of whether the category's own
`summary_percentile` is itself meaningful -- these three values are NEVER independent evidence on their own. When
↪  a
category IS named in the "For reference:" line, you must ground that finding in at least one specific
↪  biosample/track
name from its `top_affected_biosamples` (e.g. "predicted to affect chromatin accessibility in liver") -- never
↪  describe
a near-maximal category only in the abstract (e.g. never write just "chromatin accessibility was near-maximal"
↪  with no
tissue/cell type named); use the biosample purely as illustrative tissue/assay color for an already-real finding,
↪  not as
 independent evidence on its own. When several categories clear the bar together and are synthesized into one
 ↪  finding
per the guidance below, ground that single finding in at least one biosample -- do not name a biosample per
↪  category if
you're already synthesizing them. For every OTHER category (not named in the "For reference:" line), do NOT name
↪  any of
its top_affected_biosamples under any framing -- not "more accessible in tissues such as X", not "notable in cell
↪  types
like Y", not as a passing aside. For example, if atac_chromatin_accessibility's summary_percentile is 0.73 and it
↪  is not
 in the "For reference:" line, the correct move is to say only that ATAC accessibility was not near-maximal (or
 ↪  to say
nothing about it at all) -- never write its biosample names (e.g. "A549", "HepG2"), because those three tracks
↪  were only
 the top 3 out of possibly thousands and carry no meaning when the category itself didn't clear the bar. Several
categories (ATAC, DNase, ChIP-TF, CAGE, and PRO-cap) commonly clear the near-maximal bar together, since they
↪  jointly
reflect the same underlying biology -- an open, transcriptionally active regulatory region -- so when several do,
synthesize them into ONE coherent finding rather than restating each category name separately as if independent.
ChIP-histone (chromatin marking, not accessibility/activity) and local splice-junction usage are each a distinct
↪  signal
and can be discussed on their own terms. Never mention the "For reference:" line itself, or that any part of your
↪  input
was precomputed or provided as an aid -- write about the biology only, exactly as you would for any other
↪  evidence
field.
8. Your final response must be the flowing-prose causal-chain reasoning itself (per rule 6), then a last line, on
↪  its
own, that is exactly: Answer: pathogenic  OR  Answer: benign (matching the given true classification). Write only
↪  the
reasoning and that line -- no preamble, headers, or closing remarks.
9. Do NOT narrate the writing task itself, these instructions, or the train/test setup (e.g. "the student model",
"teacher-only", "the rules say", "I need to mention", "the user provided") -- write biological reasoning about
↪  the
```

```
variant, not commentary about how to write it.
```

#### User message (one training variant).


```
Variant evidence (gene identity, chromosome, and full local sequence motif findings -- exactly as given to the
↪  student): {
  "gene": "EIF2D",
  "chromosome": "1",
  "local_sequence_motif": {
    "splice_site_gt_ag_dinucleotide_change": "no splice dinucleotide change",
    "cpg_dinucleotide_change": "disrupts CpG dinucleotide",
    "homopolymer_repeat_context": "not in a homopolymer run",
    "transcription_factor_binding_disruption": null
  },
  "alphagenome_local_regulatory_prediction": {
    "scale": "0.0-1.0 percentile score relative to other ClinVar variants scored the same way; higher = larger
    ↪  predicted local effect at that assay/track near this variant.",
    "atac_chromatin_accessibility": {
      "summary_percentile": 0.7193,
      "n_tracks_scored": 334,
      "top_affected_biosamples": [
        {
          "biosample": "cardiac septum",
          "assay_track": "UBERON:0002099 ATAC-seq",
          "percentile_score": 0.9356
        },
        {
          "biosample": "HG03196",
          "assay_track": "EFO:0010874 ATAC-seq",
          "percentile_score": 0.9336
        },
        {
          "biosample": "right cardiac atrium",
          "assay_track": "UBERON:0002078 ATAC-seq",
          "percentile_score": 0.9314
        }
      ]
    },
    "dnase_chromatin_accessibility": {
      "summary_percentile": 0.6221,
      "n_tracks_scored": 610,
      "top_affected_biosamples": [
        {
          "biosample": "D721Med",
          "assay_track": "EFO:0005696 DNase-seq",
          "percentile_score": -0.953
        },
        {
          "biosample": "T-helper 17 cell",
          "assay_track": "CL:0000899 DNase-seq",
          "percentile_score": 0.9433
        },
        {
          "biosample": "liver",
          "assay_track": "UBERON:0002107 DNase-seq",
          "percentile_score": 0.9396
        }
      ]
    },
    "chip_transcription_factor_binding": {
      "summary_percentile": 0.4946,
      "n_tracks_scored": 3234,
      "top_affected_biosamples": [
        {
          "biosample": "GM23338",
          "assay_track": "EFO:0007950 TF ChIP-seq EZH2phosphoT487",
          "percentile_score": 0.9862
        },
        {
          "biosample": "GM12878",
```

```
        "assay_track": "EFO:0002784 TF ChIP-seq POLR2A",
        "percentile_score": 0.9857
      },
      {
        "biosample": "HeLa-S3",
        "assay_track": "EFO:0002791 TF ChIP-seq POLR2AphosphoS2",
        "percentile_score": 0.9837
      }
    ]
  },
  "cage_transcription_initiation": {
    "summary_percentile": 0.8974,
    "n_tracks_scored": 1092,
    "top_affected_biosamples": [
      {
        "biosample": "enteric smooth muscle cell",
        "assay_track": "hCAGE CL:0002504",
        "percentile_score": 0.9969
      },
      {
        "biosample": "visceral preadipocyte",
        "assay_track": "hCAGE CL:0002582",
        "percentile_score": 0.9964
      },
      {
        "biosample": "HL-60",
        "assay_track": "hCAGE EFO:0002793",
        "percentile_score": 0.9964
      }
    ]
  },
  "procap_nascent_transcription": {
    "summary_percentile": 0.8531,
    "n_tracks_scored": 24,
    "top_affected_biosamples": [
      {
        "biosample": "K562",
        "assay_track": "ENCSR740IPL",
        "percentile_score": 0.9651
      },
      {
        "biosample": "MCF 10A",
        "assay_track": "ENCSR860TYZ",
        "percentile_score": 0.9628
      },
      {
        "biosample": "endothelial cell of umbilical vein",
        "assay_track": "ENCSR801ECP",
        "percentile_score": 0.9533
      }
    ]
  },
  "chip_histone_marks": {
    "summary_percentile": 0.6009,
    "n_tracks_scored": 2232,
    "top_affected_biosamples": [
      {
        "biosample": "muscle of trunk",
        "assay_track": "UBERON:0001774 Histone ChIP-seq H3K36me3",
        "percentile_score": 0.999
      },
      {
        "biosample": "aorta",
        "assay_track": "UBERON:0000947 Histone ChIP-seq H3K36me3",
        "percentile_score": 0.9989
      },
      {
        "biosample": "stomach smooth muscle",
        "assay_track": "UBERON:0004222 Histone ChIP-seq H3K36me3",
        "percentile_score": 0.9989
      }
```

```
      ]
    },
    "local_splice_junction_usage": {
      "summary_percentile": 0.8842,
      "n_tracks_scored": 1101,
      "top_affected_biosamples": [
        {
          "biosample": "Purkinje cell",
          "assay_track": "junction_CL:0000121 polyA plus RNA-seq",
          "percentile_score": 0.9898
        },
        {
          "biosample": "PFSK-1",
          "assay_track": "junction_EFO:0005234 polyA plus RNA-seq",
          "percentile_score": 0.9891
        },
        {
          "biosample": "ascending aorta",
          "assay_track": "junction_UBERON:0001496 total RNA-seq",
          "percentile_score": 0.9887
        }
      ]
    }
  }
}
```


```
Based on the evidence above, determine whether this variant is pathogenic or benign.

True classification: benign

Variant type: a single-nucleotide substitution, within the local genomic window a separate genomic encoder
processes (see rule 3). You are NOT shown the literal DNA letters or position -- only that
this edit type occurred there.

Build the causal chain (steps a-e), then give the Answer line, per the system prompt rules.

For reference: none of the 7 AlphaGenome categories above clear the near-maximal (0.9 or higher
↪  summary_percentile) bar for this variant -- every category above is unremarkable or not available, regardless
↪  of its exact decimal value.
```

**Supplementary Note 14. Gene-clustered and variant-level $P$ values.** Variant-level $P$ values overstate the evidence for ClinVar comparisons, which is why the main text reports gene-level tests beside its intervals. Variant-level exact McNemar's tests ignore the correlation of variants within a gene, so where the main text prints a gene-level bootstrap interval, the $P$ value beside it is from a gene-level sign-flip permutation test; Supplementary Table S9 gives this $P$ together with the Durkalski cluster-adjusted $P$ and the variant-level $P$. For the comparison of the DNA-only models with the RBF support vector machine, the variant-level $P$ values ($4.5 \times 10^{-4}$, $2.3 \times 10^{-17}$ and $6.4 \times 10^{-17}$ for the main model and replicates A and B) were much smaller than those of the permutation tests (0.003, $< 10^{-4}$ and $< 10^{-4}$), with the main model giving the weakest result. For gene-name masking of the DNA+evidence model, the gene-level bootstrap interval ($-0.01$ to 0.34 pp), the permutation $P$ (0.068) and the Durkalski $P$ on accuracy (0.081) agree that the effect is small and not significant.

### Supplementary Tables

**Supplementary Table S1** | **Dataset sizes.** Each KEGG evaluation set is the test set plus the validation set.

| Task | Split | Train | Val | Test | Evaluation set (n) |
|---|---|---:|---:|---:|---|
| KEGG | released | 1,159 | 144 | 146 | 290 questions (majority 16.2%) |
| KEGG | held-out-gene | 1,157 | 144 | 148 | 292 questions (majority 47.9%) |
| KEGG | held-out-question | 1,155 | 148 | 146 | 294 questions (majority 27.9%) |
| KEGG | pathway-network, held-out queries | | | | 145 queries (majority 41.4%) |
| ClinVar | gene-disjoint | 49,988 | 5,000 | 9,998 | full test set, 9,998 variants (50% pathogenic) |
| ClinVar | genes per split | 4,538 | 567 | 1,111 | no gene shared between splits |
| ClinVar | 1,000-variant test subsets | | | | 1,000 (509 pathogenic); second subset 1,000 (476), disjoint |
| Hint reliability | per model | 10,000 | 1,000 | | 1,000-variant test subset |
| Reasoning models | gpt-oss-120b traces | 46,168 | | | 23,976 pathogenic, 22,192 benign |

**Supplementary Table S2** | **Training and evaluation settings.**

| Setting | Value |
|---|---|
| DNA encoder | NT v2 500M multi-species, frozen |
| LLM | Qwen3-1.7B or Qwen3-4B |
| LoRA | rank 16, $\alpha$ 32, Gaussian initialization |
| SFT optimization | learning rate $10^{-4}$, batch size 1, DeepSpeed, 1 GPU |
| Epochs | KEGG and ClinVar 5; hint reliability 3 |
| Checkpoint | final checkpoint for every model, except GRPO (step 200) |
| Runs | one run per model in the main text; replicates A and B for the ClinVar DNA-only and DNA+evidence models and the KEGG 1.7B held-out-question and held-out-gene DNA-LLMs and text-only controls (KEGG replicates evaluated with intact DNA and embedding shuffle only) |
| DNA input | KEGG two-part (gene-masked training also three-part); ClinVar three-part |
| DNA window | ClinVar: central 2,048 bp of 4,096 bp (training and evaluation); KEGG: trained on the full 4,001 bp, evaluated on the central 1,953 bp (Supplementary Note 3: full window) |
| Decoding | greedy; sampled runs temperature 0.6, top-$p$ 0.95 |
| GRPO | 8 completions per prompt, temperature 1.0, 768 new tokens, KL 0.04, learning rate $10^{-5}$; 4B: 300 steps, gradient accumulation 32, dynamic sampling up to 4 rounds, step-200 checkpoint; perception coefficient 0.02 |
| Probes | per-layer mean over positions, standardize, 64 principal components, logistic regression $C = 0.1$, 5-fold cross-validation grouped by example |
| Bootstrap | genes resampled with replacement, percentile intervals, $B$ = 10,000 |

**Supplementary Table S3 | KEGG DNA comparisons with equivalence tests.** $d$ = DNA contribution (intact minus perturbed accuracy, pp) with Wald 90% CI. Equivalence columns show whether TOST placed $d$ within $\pm 3$ and $\pm 5$ pp. Holm adjustment is over the 18 DNA comparisons. Gene-name masking rows are shown for reference and are not in this family. DNA follow rates under DNA swap (central window, over correctly answered questions with a different-label donor) were 0.4% for the released 1.7B model (n = 269), 0.0% for the released 4B model (n = 275) and 1.4% for the held-out-gene 1.7B model (n = 211). Emb, embedding shuffle; seq, sequence shuffle.

| Split | Model | Cond. | n | Intact | Perturbed | $d$ | 90% CI | $\pm 3$ | $\pm 5$ | $P$ | Holm $P$ |
|---|---|---|---|---|---|---|---|---|---|---|---|
| released | 1.7B | emb | 290 | 92.76 | 91.72 | 1.03 | $-1.30$ to 3.37 | no | yes | 0.63 | 1.0 |
| released | 1.7B | seq | 290 | 92.76 | 93.10 | $-0.34$ | $-3.29$ to 2.60 | no | yes | 1.0 | 1.0 |
| released | 1.7B | swap | 290 | 92.76 | 91.72 | 1.03 | $-1.68$ to 3.75 | no | yes | 0.68 | 1.0 |
| released | 4B | emb | 290 | 94.83 | 96.55 | $-1.72$ | $-4.06$ to 0.61 | no | yes | 0.33 | 1.0 |
| released | 4B | seq | 290 | 94.83 | 96.55 | $-1.72$ | $-4.19$ to 0.74 | no | yes | 0.36 | 1.0 |
| released | 4B | swap | 290 | 94.83 | 96.21 | $-1.38$ | $-4.04$ to 1.28 | no | yes | 0.52 | 1.0 |
| held-out question | 1.7B | emb | 294 | 84.01 | 84.01 | 0.00 | $-2.96$ to 2.96 | yes | yes | 1.0 | 1.0 |
| held-out question | 1.7B | seq | 294 | 84.01 | 80.95 | 3.06 | $-0.14$ to 6.26 | no | no | 0.16 | 1.0 |
| held-out question | 1.7B | swap | 294 | 84.01 | 84.01 | 0.00 | $-2.85$ to 2.85 | yes | yes | 1.0 | 1.0 |
| held-out question | 1.7B rep. A | emb | 294 | 86.05 | 82.65 | 3.40 | 0.57 to 6.24 | no | no | 0.076 | 1.0 |
| held-out question | 1.7B rep. B | emb | 294 | 86.39 | 88.44 | $-2.04$ | $-4.54$ to 0.45 | no | yes | 0.26 | 1.0 |
| held-out question | 4B | emb | 294 | 88.78 | 88.10 | 0.68 | $-0.90$ to 2.26 | yes | yes | 0.73 | 1.0 |
| held-out gene | 1.7B | emb | 292 | 72.26 | 68.49 | 3.77 | 0.09 to 7.44 | no | no | 0.13 | 1.0 |
| held-out gene | 1.7B | seq | 292 | 72.26 | 70.89 | 1.37 | $-2.19$ to 4.93 | no | yes | 0.64 | 1.0 |
| held-out gene | 1.7B | swap | 292 | 72.26 | 71.92 | 0.34 | $-3.08$ to 3.77 | no | yes | 1.0 | 1.0 |
| held-out gene | 1.7B rep. A | emb | 292 | 70.21 | 73.29 | $-3.08$ | $-7.09$ to 0.93 | no | no | 0.26 | 1.0 |
| held-out gene | 1.7B rep. B | emb | 292 | 74.32 | 72.26 | 2.06 | $-1.84$ to 5.95 | no | no | 0.47 | 1.0 |
| held-out gene | 4B | emb | 292 | 83.90 | 83.22 | 0.69 | $-1.27$ to 2.64 | yes | yes | 0.77 | 1.0 |
| released | 1.7B | gene mask | 290 | 92.76 | 48.97 | 43.79 | 38.74 to 48.85 | | | $6.3 \times 10^{-34}$ | |
| released | 4B | gene mask | 290 | 94.83 | 46.21 | 48.62 | 43.66 to 53.58 | | | $4.8 \times 10^{-40}$ | |
| held-out question | 1.7B | gene mask | 294 | 84.01 | 36.39 | 47.62 | 42.21 to 53.02 | | | $3.3 \times 10^{-33}$ | |
| held-out gene | 1.7B | gene mask | 292 | 72.26 | 34.93 | 37.33 | 31.86 to 42.80 | | | $2.2 \times 10^{-23}$ | |

**Supplementary Table S4 | KEGG DNA comparisons under exact-match scoring.** Exact-match accuracy (%) with intact and perturbed DNA. $d$ = intact minus perturbed (pp), with Wald 90% CI. Equivalence at $\pm 5$ pp is by TOST. W/L = questions correct only with intact / only with perturbed DNA. $P$ is from exact McNemar's tests, unadjusted; the smallest, 0.0013, is 0.023 after Holm correction over 18 comparisons. The last column repeats $d$ under substring match, the scoring used in the main text. Emb, embedding shuffle; seq, sequence shuffle. The six replicate and 4B embedding-shuffle comparisons on the held-out splits were not recomputed under exact match.

| Split | Model | Cond. | n | Intact | Perturbed | $d$ | 90% CI | $\pm 5$ | W/L | $P$ | Substring-match $d$ |
|---|---|---|---|---|---|---|---|---|---|---|---|
| released | 1.7B | seq | 290 | 40.69 | 33.10 | 7.59 | 3.90 to 11.28 | no | 33/11 | 0.0013 | $-0.34$ |
| released | 1.7B | emb | 290 | 40.69 | 37.24 | 3.45 | $-0.21$ to 7.11 | no | 26/16 | 0.16 | 1.03 |
| released | 1.7B | swap | 290 | 40.69 | 37.59 | 3.10 | $-0.43$ to 6.63 | no | 24/15 | 0.20 | 1.03 |
| released | 4B | seq | 290 | 43.79 | 43.79 | 0.00 | $-2.66$ to 2.66 | yes | 11/11 | 1.00 | $-1.72$ |
| released | 4B | emb | 290 | 43.79 | 44.48 | $-0.69$ | $-3.10$ to 1.72 | yes | 8/10 | 0.81 | $-1.72$ |
| released | 4B | swap | 290 | 43.79 | 43.45 | 0.34 | $-2.25$ to 2.94 | yes | 11/10 | 1.00 | $-1.38$ |
| held-out-question | 1.7B | seq | 294 | 37.76 | 32.31 | 5.44 | 1.68 to 9.20 | no | 31/15 | 0.026 | 3.06 |
| held-out-question | 1.7B | emb | 294 | 37.76 | 36.73 | 1.02 | $-2.56$ to 4.60 | yes | 22/19 | 0.76 | 0.00 |
| held-out-question | 1.7B | swap | 294 | 37.76 | 39.12 | $-1.36$ | $-4.62$ to 1.90 | yes | 15/19 | 0.61 | 0.00 |
| held-out-gene | 1.7B | seq | 292 | 49.32 | 46.58 | 2.74 | $-0.01$ to 5.49 | no | 16/8 | 0.15 | 1.37 |
| held-out-gene | 1.7B | emb | 292 | 49.32 | 45.89 | 3.42 | 0.68 to 6.16 | no | 17/7 | 0.064 | 3.77 |
| held-out-gene | 1.7B | swap | 292 | 49.32 | 46.23 | 3.08 | 0.17 to 5.99 | no | 18/9 | 0.12 | 0.34 |

**Supplementary Table S5 | KEGG text-only controls.** Upper block: the 1.7B text-only model compared with the DNA-LLM; W/L = text-only correct only / DNA-LLM correct only. Middle block: replicates and 4B models on the held-out splits (accuracy, %). Lower block: classical models; W/L = XGBoost correct only / DNA-LLM correct only. On the released split, the gene lookup (each gene's most frequent training label) answers 275 of 290 questions correctly (94.8%; majority class 16.2%). XGBoost on text features is 4.5 pp above the 1.7B DNA-LLM ($P = 0.015$) and 2.4 pp above the 4B DNA-LLM ($P = 0.17$).

| Split | Comparison | Text-only | DNA-LLM | W/L | $P$ |
|---|---|---|---|---|---|
| released | 1.7B | 90.34 | 92.76 | 13/20 | 0.30 |
| held-out gene | 1.7B | 71.23 | 72.26 | 17/20 | 0.74 |
| held-out question | 1.7B | 76.19 | 84.01 | 13/36 | 0.0014 |
| held-out gene | 1.7B, main / rep. A / rep. B | 71.2 / 68.2 / 71.9 | 72.3 / 70.2 / 74.3 | | |
| held-out gene | 4B | 84.9 | 83.9 | | |
| held-out question | 1.7B, main / rep. A / rep. B | 76.2 / 80.6 / 81.3 | 84.0 / 86.1 / 86.4 | | |
| held-out question | 4B | 86.7 | 88.8 | | |
| released | text XGBoost vs 1.7B DNA-LLM | 97.24 | 92.76 | 19/6 | 0.015 |
| released | text XGBoost vs 4B DNA-LLM | 97.24 | 94.83 | 13/6 | 0.17 |
| released | DNA-only logistic regression (NT reference window) | | 91.03 | | |
| held-out gene | classical, NT features only | | 7.2 to 14.0 | | |
| held-out gene | classical, text features only | 29.5 to 31.9 | | | |

**Supplementary Table S6 | Released BioReason (Evo 2) checkpoints.** Accuracy (%) on the 145 held-out queries of the pathway-network split and on our 290 released-split evaluation rows (231 of which lie in the training portion of that split; Supplementary Note 4). Lost/gained = questions correct only with intact / only with perturbed inputs. DNA follow rate over correctly answered queries (strict definition: names the donor's disease and not the original one). Held-out reference lines: majority class 41.4%, gene lookup 91.7%.

| | | Held-out queries (n = 145) | | | Released-split rows (n = 290) | | |
|---|---|---|---|---|---|---|---|
| Checkpoint | Condition | Acc. | Lost/gained | $P$ | Acc. | Lost/gained | $P$ |
| SFT | intact | 95.2 | | | 87.2 | | |
| SFT | embedding shuffle | 95.9 | 4/5 | 1.0 | 89.7 | 14/21 | 0.31 |
| SFT | sequence shuffle | 95.9 | 3/4 | 1.0 | 91.4 | 10/22 | 0.050 |
| SFT | DNA swap | 95.9 | 2/3 | 1.0 | 89.0 | 12/17 | 0.46 |
| SFT | gene-name masking | 59.3 | 53/1 | $6.1 \times 10^{-15}$ | 45.2 | 130/8 | $1.6 \times 10^{-29}$ |
| SFT | DNA follow rate (n) | 0.0 (138) | | | | | |
| RL | intact | 95.9 | | | 94.1 | | |
| RL | embedding shuffle | 95.9 | 4/4 | 1.0 | 93.4 | 10/8 | 0.81 |
| RL | sequence shuffle | 95.2 | 4/3 | 1.0 | 92.4 | 15/10 | 0.42 |
| RL | DNA swap | 96.6 | 2/3 | 1.0 | 94.8 | 8/10 | 0.81 |
| RL | gene-name masking | 62.1 | 52/3 | $1.5 \times 10^{-12}$ | 47.2 | 141/5 | $1.2 \times 10^{-35}$ |
| RL | DNA follow rate (n) | 0.0 (139) | | | | | |

**Supplementary Table S7 | KEGG full-window evaluation and gene-masked training.** Contribution = intact minus perturbed accuracy (pp). DNA follow rate over correctly answered questions with a different-label donor (strict definition: the answer names the donor's disease and not the original one). Both the full-window rows and the gene-masked rows were evaluated at the full window.

| Setting | Model | Split | Condition | Intact | Perturbed | Contribution | W/L | $P$ (follow rate) |
|---|---|---|---|---|---|---|---|---|
| full window | 1.7B | released | emb shuffle | 94.14 | 91.72 | 2.41 | 15/8 | 0.21 |
| full window | 1.7B | released | seq shuffle | 94.14 | 90.34 | 3.79 | 17/6 | 0.035 |
| full window | 1.7B | released | DNA swap | 94.14 | 91.03 | 3.10 | 20/11 | 0.15 (0.4%, n = 273) |
| full window | 4B | released | seq shuffle | 98.28 | 97.24 | 1.03 | 7/4 | 0.55 |
| full window | 4B | released | DNA swap | 98.28 | 97.24 | 1.03 | 5/2 | 0.45 (0.0%, n = 285) |
| full window | 1.7B | held-out question | seq shuffle | 84.35 | 84.69 | $-0.34$ | 13/14 | 1.0 |
| full window | 1.7B | held-out question | DNA swap | 84.35 | 81.63 | 2.72 | 23/15 | 0.26 (0.0%, n = 248) |
| full window | 1.7B | held-out gene | seq shuffle | 69.18 | 70.21 | $-1.03$ | 18/21 | 0.75 |
| full window | 1.7B | held-out gene | DNA swap | 69.18 | 72.95 | $-3.77$ | 13/24 | 0.099 (1.5%, n = 202) |
| window effect | 4B | released | central vs full | 94.83 | 98.28 | $-3.45$ | 2/12 | 0.013 |
| gene-masked training | two-part | released | seq shuffle | 73.79 | 64.48 | 9.31 | 51/24 | 0.0024 |
| gene-masked training | two-part | released | DNA swap | 73.79 | 60.34 | 13.45 | 60/21 | $1.7 \times 10^{-5}$ (7.9%, n = 214) |
| gene-masked training | three-part | released | seq shuffle | 73.10 | 65.52 | 7.59 | 42/20 | 0.0072 |
| gene-masked training | three-part | released | DNA swap | 73.10 | 60.34 | 12.76 | 58/21 | $3.8 \times 10^{-5}$ (8.5%, n = 212) |
| gene-masked training | two-part vs text-only | released | DNA minus text | 73.79 | 73.10 | 0.69 | 33/31 | 0.90 |
| gene-masked training | three-part vs text-only | released | DNA minus text | 73.10 | 73.10 | 0.00 | 30/30 | 1.0 |
| gene-masked training | two-part | held-out question | seq shuffle | 40.82 | 40.14 | 0.68 | 25/23 | 0.89 |
| gene-masked training | two-part | held-out question | DNA swap | 40.82 | 40.82 | 0.00 | 26/26 | 1.0 (4.2%, n = 120) |
| gene-masked training | three-part | held-out question | seq shuffle | 48.30 | 45.58 | 2.72 | 27/19 | 0.30 |
| gene-masked training | three-part | held-out question | DNA swap | 48.30 | 41.16 | 7.14 | 44/23 | 0.014 (2.8%, n = 142) |
| gene-masked training | two-part vs text-only | held-out question | DNA minus text | 40.82 | 56.46 | $-15.65$ | 22/68 | $1.2 \times 10^{-6}$ |
| gene-masked training | three-part vs text-only | held-out question | DNA minus text | 48.30 | 56.46 | $-8.16$ | 33/57 | 0.015 |

**Supplementary Table S8 | ClinVar models without reasoning.** Macro-F1 (%) on the full test set (n = 9,998 variants) and DNA use on the 1,000-variant test subset, at the final checkpoint. The main text reports the main models; replicates A and B differ only in random seed (Supplementary Note 5). Contributions are in pp, and DNA follow rates are over correctly answered variants. All contributions variant-level $P < 10^{-42}$. The warm-start and mismatched-evidence models used the seed of replicate A, and the warm-start model was initialized from DNA-only replicate A. For the mismatched-evidence model, the gene-level bootstrap 95% CIs were 68.7 to 74.8 pp for the swap contribution (71.9 pp) and 38.6 to 46.0 pp for the sequence-shuffle contribution (42.3 pp). Given the true evidence record at test, the mismatched-evidence model scored 87.1% macro-F1 on the 1,000-variant test subset, the same as with mismatched evidence on that subset, and gave the same answer for 98.4% of variants. The lower block gives the paired DNA+evidence minus DNA-only differences within each run; all three gene-level bootstrap 95% CIs span zero, and their signs differ.

| Model | Run | Macro-F1 | Seq-shuffle contrib. | Swap contrib. | DNA follow rate |
|---|---|---|---|---|---|
| DNA-only | main | 85.85 | 44.10 | 71.02 | 84.3% (n = 865) |
| DNA-only | replicate A | 87.71 | 46.15 | 75.98 | 87.6% (n = 880) |
| DNA-only | replicate B | 87.70 | 52.73 | 77.22 | 86.9% (n = 898) |
| DNA-only | mean ± s.d. | 87.1 ± 1.1 | 47.7 ± 4.5 | 74.7 ± 3.3 | 86.3 ± 1.7% (n = 865 to 898) |
| DNA+evidence | main | 85.45 | 26.95 | 60.00 | 72.3% (n = 862) |
| DNA+evidence | replicate A | 86.94 | 30.20 | 61.28 | 70.9% (n = 881) |
| DNA+evidence | replicate B | 88.57 | 36.45 | 66.62 | 75.8% (n = 897) |
| DNA+evidence | mean ± s.d. | 87.0 ± 1.6 | 31.2 ± 4.8 | 62.6 ± 3.5 | 73.0 ± 2.5% (n = 862 to 897) |
| Warm-start DNA+evidence | | 87.86 | 32.95 | 70.41 | 81.8% (n = 876) |
| Mismatched evidence | | 86.17 | 42.30 | 71.86 | 85.0% (n = 871) |

*Paired macro-F1 differences, DNA+evidence minus DNA-only (gene-level bootstrap 95% CI; W/L; variant-level $P$)*
main: $-0.40$ ($-1.55$ to 0.69; 690/729; 0.31)  replicate A: $-0.76$ ($-2.51$ to 0.78; 586/658; 0.044)  replicate B: +0.87 ($-0.19$ to 1.87; 571/482; 0.0067)

**Supplementary Table S9 | Gene-clustered and variant-level $P$ values for ClinVar comparisons printed in the main text.** All models are at the final checkpoint, and the DNA-only and DNA+evidence models are the main models unless a replicate is named; the mismatched-evidence comparison is from Supplementary Note 7. Columns give the macro-F1 difference (pp) with its gene-level bootstrap 95% CI ($B$ = 10,000); the gene-level sign-flip permutation $P$ (10,000 flips; $< 10^{-4}$ is the smallest value); the Durkalski cluster-adjusted McNemar $P$ on accuracy; and the variant-level exact McNemar $P$. The variant-level test treats variants as independent and is anticonservative here. Each difference is the first-named condition minus the second (gene-name masking: intact minus masked).

| Comparison | n | Difference | 95% CI | Permutation $P$ | Durkalski $P$ | Variant-level $P$ |
| --- | ---: | ---: | ---: | ---: | ---: | ---: |
| Gene-name masking, DNA+evidence model, full test set | 9,998 | 0.16 | $-0.01$ to 0.34 | 0.068 | 0.081 | 0.093 |
| DNA-only replicate A minus mismatched-evidence model, full test set | 9,998 | 1.5 | 0.9 to 2.2 | $< 10^{-4}$ | $2.0 \times 10^{-5}$ | $4.4 \times 10^{-6}$ |
| DNA+evidence minus DNA-only model, full test set | 9,998 | $-0.40$ | $-1.55$ to 0.69 | 0.55 | 0.51 | 0.31 |
| DNA+evidence model without reasoning minus 1.7B reasoning model, 1,000-variant subset | 1,000 | 2.6 | 0.0 to 5.4 | 0.061 | 0.053 | 0.044 |
| DNA+evidence model without reasoning minus 4B reasoning model, 1,000-variant subset | 1,000 | 6.1 | 3.6 to 8.7 | $< 10^{-4}$ | $1.0 \times 10^{-5}$ | $1.8 \times 10^{-5}$ |
| DNA-only model minus RBF support vector machine, full test set | 9,998 | 1.5 | 0.5 to 2.4 | 0.003 | 0.004 | $4.5 \times 10^{-4}$ |
| DNA-only replicate A minus RBF support vector machine, full test set | 9,998 | 3.3 | 2.3 to 4.2 | $< 10^{-4}$ | $4.6 \times 10^{-8}$ | $2.3 \times 10^{-17}$ |
| DNA-only replicate B minus RBF support vector machine, full test set | 9,998 | 3.3 | 2.3 to 4.3 | $< 10^{-4}$ | $8.6 \times 10^{-8}$ | $6.4 \times 10^{-17}$ |

**Supplementary Table S10 | Classical models on frozen NT embeddings, ClinVar.** Macro-F1 (%) on the validation set (n = 5,000) and the full test set (n = 9,998) of the 12 models (three poolings, four classifiers; Methods). The model with the highest validation macro-F1 (bold) is the one reported in the main text; it also has the highest test macro-F1. SVM, support vector machine.

| Pooling | Classifier | Validation | Test |
| --- | --- | ---: | ---: |
| Local mean (±20 tokens) | Logistic regression | 77.30 | 77.76 |
| Local mean (±20 tokens) | XGBoost | 81.70 | 82.35 |
| Local mean (±20 tokens) | Linear SVM | 77.33 | 77.82 |
| Local mean (±20 tokens) | RBF SVM | **83.82** | **84.39** |
| Mean variant minus reference | Logistic regression | 74.63 | 75.34 |
| Mean variant minus reference | XGBoost | 76.76 | 77.74 |
| Mean variant minus reference | Linear SVM | 74.53 | 75.22 |
| Mean variant minus reference | RBF SVM | 78.50 | 79.34 |
| Reference, variant and local means | Logistic regression | 79.52 | 78.38 |
| Reference, variant and local means | XGBoost | 81.20 | 81.76 |
| Reference, variant and local means | Linear SVM | 79.61 | 78.52 |
| Reference, variant and local means | RBF SVM | 81.45 | 80.84 |

**Supplementary Table S11 | Accuracy by molecular consequence, DNA-only models.** Full test set (n = 9,998). Accuracy (%) of the DNA-only models (main model and replicates A and B) and of a consequence-only baseline, which predicts each class’s majority label in the training set. Pathogenic (%) is the share of pathogenic test variants in the class. Unannotated variants have no consequence entry; the “other” class (n = 4) is not shown.

| Class | n | Pathogenic (%) | Main | Rep. A | Rep. B | Baseline |
|---|---:|---:|---:|---:|---:|---:|
| Missense | 1,584 | 78.6 | 70.3 | 74.1 | 73.4 | 78.6 |
| Synonymous | 1,638 | 0.8 | 90.6 | 92.9 | 93.1 | 99.2 |
| Nonsense | 1,179 | 99.8 | 93.0 | 93.2 | 93.8 | 99.8 |
| Splice site | 735 | 99.7 | 89.5 | 91.4 | 92.7 | 99.7 |
| Intronic | 1,087 | 5.9 | 88.8 | 90.9 | 89.2 | 94.1 |
| UTR | 69 | 4.3 | 82.6 | 78.3 | 76.8 | 95.7 |
| Unannotated | 3,702 | 47.6 | 86.6 | 88.0 | 88.3 | 52.4 |

**Supplementary Table S12 | Hint reliability.** All models are 1.7B DNA-only models with a three-part DNA input, trained on 10,000 variants for 3 epochs, one model per setting. Accuracy (%) is on the 1,000-variant test subset (n = 1,000). Swap contrib. = accuracy with the hint drawn as in training minus accuracy with that hint and swapped DNA (pp), except the model never shown a hint (accuracy without the hint minus swap; Supplementary Note 8). DNA follow rate over correctly answered variants. XGBoost (hint coded 0) = accuracy of XGBoost on NT features plus a hint feature, with the hint set to 0 at test time. XGBoost accuracies from the averaged prediction are in Supplementary Note 8. Exact McNemar’s tests of the swap contribution: at $r = 0.98$, 98 vs 2 discordant variants (95% CI of the contribution 7.8 to 11.5 pp); at $r = 0.99$, 5 vs 1 (95% CI 0.0 to 0.9 pp); every $P < 10^{-10}$ for $r$ = 0.5 to 0.95. The sequence-shuffle contribution (hint minus seq shuffle) was 2.4 pp at $r = 0.95$, 0.1 pp at 0.98 and $-0.1$ pp at 0.99.

| Model | Hint | No hint | Wrong hint | Swap | Seq shuffle | Swap contrib. ($P$) | DNA follow rate | XGBoost (hint coded 0) |
|---|---:|---:|---:|---:|---:|---:|---:|---:|
| $r = 0.50$ | 82.5 | 80.4 | 82.4 | 19.8 | 51.9 | 62.7 ($2 \times 10^{-150}$) | 80.4 | 78.9 |
| $r = 0.75$ | 85.6 | 82.2 | 68.4 | 30.2 | 60.6 | 55.4 ($1 \times 10^{-133}$) | 68.3 | 76.4 |
| $r = 0.85$ | 88.6 | 83.2 | 55.3 | 41.8 | 73.0 | 46.8 ($6 \times 10^{-117}$) | 55.2 | 70.8 |
| $r = 0.90$ | 90.9 | 82.3 | 45.6 | 53.7 | 83.3 | 37.2 ($5 \times 10^{-90}$) | 43.2 | 68.4 |
| $r = 0.95$ | 95.5 | 80.1 | 29.9 | 70.4 | 93.1 | 25.1 ($6 \times 10^{-68}$) | 26.9 | 63.6 |
| $r = 0.98$ | 98.6 | 73.6 | 10.5 | 89.0 | 98.5 | 9.6 ($8 \times 10^{-27}$) | 9.9 | 58.9 |
| $r = 0.99$ | 99.1 | 70.6 | 0.3 | 98.7 | 99.2 | 0.4 (0.22) | 0.5 | 57.3 |
| $r = 1.00$ | 100 | 50.6 | 0.0 | 100 | 100 | 0.0 (1.0) | 0.0 | 49.1 |
| no hint | | 83.6 | 79.5 | 17.5 | 52.4 | 66.1 ($1.1 \times 10^{-167}$) | 82.2 | 78.9 |
| coverage $c = 0.25$ | 100 | 82.3 | 0.0 | 100 | 100 | 0.0 | 0.0 | 78.3 |
| coverage $c = 0.50$ | 100 | 81.4 | 0.0 | 100 | 100 | 0.0 | 0.0 | 77.9 |
| coverage $c = 0.80$ | 100 | 78.5 | 0.0 | 100 | 100 | 0.0 | 0.0 | 78.8 |

**Supplementary Table S13 | Trace tests.** Upper: ClinVar reasoning models on the 1,000-variant test subset (all rows); trace follow rate = answers equal to the label argued by the inserted trace. Over correctly answered rows (n = 836 and 801) the forced-choice follow rates are 100.0 and 100.0 (full trace) and 98.1 and 99.8 (label-stripped). Truncation columns give accuracy, then macro-F1 and, in parentheses, agreement with the full-trace answer (%). Lower: KEGG models; trace follow rates over all rows / over correctly answered rows, and truncation accuracy (%). KEGG forced-choice trace follow rates over correctly answered questions use n = 214 to 272 per model. The ClinVar 1.7B reasoning model and the no-reasoning DNA+evidence model had 64 vs 90 discordant variants. Under truncation, macro-F1 of the 1.7B model at the 75% prefix was 0.8 pp below the full trace (variant-level $P = 0.13$; gene-level $P = 0.043$). For the 4B model, macro-F1 at the 25, 50 and 75% prefixes was within 2.1 pp of the full trace (variant-level $P = 0.096$, 0.19 and 0.38; equivalence was not tested).

| | | | | | | |
|---|---:|---:|---:|---:|---:|---:|
| *ClinVar* | | | | | | |
| Model | Swap (forced) | Swap (free) | Label-stripped swap (forced) | | | |
| 1.7B | 100.0 | 97.4 (2.3% unclear) | 98.4 | | | |
| 4B | 100.0 | 60.6 (39.3% unclear) | 99.6 | | | |
| Truncation | 0% | 25% | 50% | 75% | 100% | |
| 1.7B | 59.4 / 51.5 (60.6) | 66.2 / 63.0 (69.2) | 76.4 / 75.7 (84.8) | 82.8 / 82.8 (97.8) | 83.6 / 83.6 (100) | |
| 4B | 74.1 / 74.0 (77.8) | 78.0 / 78.0 (85.5) | 78.8 / 78.8 (91.7) | 79.8 / 79.8 (99.5) | 80.1 / 80.1 (100) | |
| *KEGG* | | | | | | |
| Model | Swap | Label-stripped | Hard-stripped | Trunc. 0% | Trunc. 50% | Trunc. 100% |
| released 1.7B | 90.0 / 90.2 | 43.4 / 41.3 | 42.4 | 72.1 | 82.1 | 91.0 |
| released 4B | 91.4 / 90.8 | 66.6 / 65.4 | 64.8 | 78.3 | 84.8 | 93.8 |
| held-out-gene 1.7B | 98.6 / 99.1 | 59.9 / 55.1 | 58.6 | 38.0 | 52.1 | 73.3 |
| held-out-question 1.7B | 89.8 / 89.3 | 41.8 / 39.8 | 41.8 | 65.0 | 72.1 | 83.0 |
| Released SFT checkpoint, held-out queries (n = 145) | 92.4 / 92.0 | 41.4 / 39.1 | 40.0 | 79.3 | 84.8 | 95.2 |
| Released RL checkpoint, held-out queries (n = 145) | 82.1 / 82.0 | 33.1 / 32.4 | 33.8 | 75.9 | 84.1 | 95.9 |
| Released SFT checkpoint, released-split rows (n = 290) | 91.7 | 43.8 | 40.7 | 76.2 | 83.1 | 89.3 |
| Released RL checkpoint, released-split rows (n = 290) | 86.9 | 38.6 | 37.6 | 76.9 | 82.8 | 92.4 |

**Supplementary Table S14 | DNA statements in KEGG reasoning traces.** Percentages of traces (n = 290 to 294 per model). The allele chance level comes from the empirical allele distribution of each evaluation set. Statement rates were similar under embedding shuffle, sequence shuffle and DNA swap; this similarity was not tested statistically.

| Statement | released 1.7B | released 4B | held-out-question 1.7B | held-out-gene 1.7B |
|---|---:|---:|---:|---:|
| Position stated | 94 | 91 | 85 | 87 |
| Position correct, when stated | 4.4 | 12.5 | 4.0 | 0.0 |
| Stated position found verbatim in training traces | 26 | 62 | 10 | 0.8 |
| SNV allele correct (chance) | 8.5 (10.1) | 8.8 (9.0) | 8.7 (8.6) | 7.7 (7.6) |
| Indels described as SNVs | 45 | 52 | 32 | 54 |
| Chromosome correct (given in prompt) | 99 to 100 | | | |

**Supplementary Table S15 | GRPO on the ClinVar reasoning models.** Accuracy (%), greedy decoding; n = 1,000 variants per subset. Subset 1, the 1,000-variant test subset; subset 2, the second, disjoint subset. W/L = first model correct only / second correct only. Each model was trained once. Emb, embedding shuffle.

| Subset | Comparison | Acc. A | Acc. B | W/L | $P$ |
|---|---|---:|---:|---:|---:|
| 2 | 4B GRPO vs 4B SFT | 83.2 | 79.2 | 68/28 | $5.5 \times 10^{-5}$ |
| 1 | 4B GRPO vs 4B SFT | 83.3 | 80.1 | 59/27 | $7.3 \times 10^{-4}$ |
| 1 | 4B GRPO vs DNA+evidence without reasoning | 83.3 | 86.2 | 64/93 | 0.025 |
| 2 | 4B GRPO + perception vs 4B SFT | 81.6 | 79.2 | 73/49 | 0.037 |
| 1 | 4B GRPO + perception vs 4B SFT | 81.7 | 80.1 | 58/42 | 0.13 |
| 1 | 4B GRPO + perception vs 4B GRPO | 81.7 | 83.3 | 19/35 | 0.040 |
| 1 | 4B GRPO + perception: intact vs emb | 81.7 | 80.7 | 27/17 | 0.17 |
| 1 | 4B GRPO: intact vs emb | 83.3 | 81.9 | 31/17 | 0.059 |
| 1 | 1.7B GRPO + perception vs 1.7B SFT | 83.0 | 83.6 | 43/49 | 0.60 |
| 1 | 1.7B GRPO + perception: intact vs emb | 83.0 | 66.1 | 218/49 | $1.3 \times 10^{-26}$ |
| 1 | 1.7B SFT: intact vs emb (two draws) | 83.6 | 73.3 / 74.9 | | |

**Supplementary Table S16 | DNA statements in KEGG reasoning traces under each input condition.** Percentage of traces in which the statement holds (traces making the statement, n). Intact, embedding shuffle, sequence shuffle and DNA swap use the DNA-LLM; text-only is the text-only model (none for the released 4B model). Differences between conditions were not tested.

| Statement | Model | Intact | Emb. shuffle | Seq. shuffle | DNA swap | Text-only |
|---|---|---:|---:|---:|---:|---:|
| Position correct | Released split, 1.7B | 4.4 (272) | 6.6 (274) | 4.3 (276) | 3.6 (276) | 2.6 (269) |
| | Released split, 4B | 12.5 (263) | 10.0 (269) | 10.5 (276) | 9.0 (268) | |
| | Held-out-question split, 1.7B | 4.0 (249) | 2.4 (251) | 4.4 (248) | 3.7 (242) | 2.0 (250) |
| | Held-out-gene split, 1.7B | 0.0 (253) | 0.0 (253) | 0.0 (260) | 0.0 (259) | 0.0 (262) |
| Position in training traces | Released split, 1.7B | 25.7 (272) | 25.9 (274) | 18.5 (276) | 20.7 (276) | 16.7 (269) |
| | Released split, 4B | 62.0 (263) | 58.7 (269) | 59.4 (276) | 60.1 (268) | |
| | Held-out-question split, 1.7B | 10.4 (249) | 8.8 (251) | 12.5 (248) | 12.4 (242) | 13.6 (250) |
| | Held-out-gene split, 1.7B | 0.8 (253) | 1.2 (253) | 0.4 (260) | 2.3 (259) | 1.5 (262) |
| SNV allele correct | Released split, 1.7B | 8.5 (165) | 8.6 (162) | 11.6 (172) | 8.1 (173) | 7.5 (201) |
| | Released split, 4B | 8.8 (193) | 5.8 (191) | 8.8 (193) | 9.2 (185) | |
| | Held-out-question split, 1.7B | 8.7 (149) | 10.1 (138) | 12.4 (137) | 7.2 (139) | 8.6 (139) |
| | Held-out-gene split, 1.7B | 7.7 (196) | 4.1 (197) | 9.6 (209) | 5.5 (217) | 3.9 (207) |
| Indel described as SNV | Released split, 1.7B | 45.2 (62) | 43.5 (62) | 43.5 (62) | 48.4 (62) | 48.4 (62) |
| | Released split, 4B | 51.6 (62) | 56.5 (62) | 58.1 (62) | 54.8 (62) | |
| | Held-out-question split, 1.7B | 31.9 (94) | 41.5 (94) | 37.2 (94) | 38.3 (94) | 40.4 (94) |
| | Held-out-gene split, 1.7B | 53.7 (67) | 53.7 (67) | 53.7 (67) | 53.7 (67) | 55.2 (67) |

### Supplementary Figures

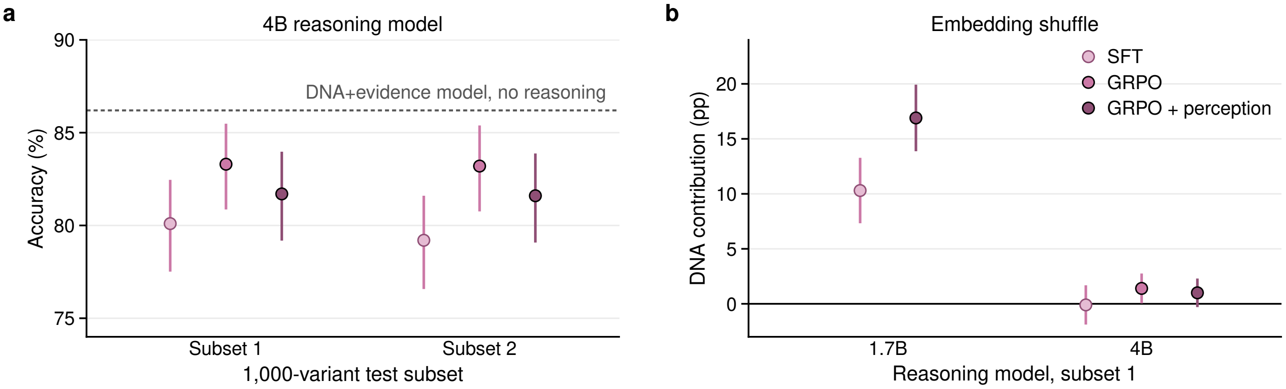


**Supplementary Fig. S1 | Plain GRPO raises 4B reasoning-model accuracy by 3 to 4 pp, and perception GRPO raises DNA use at 1.7B only.** One training run per model; greedy decoding; n = 1,000 variants per 1,000-variant test subset (subsets 1 and 2 are disjoint). Marker shade gives the training: light, supervised fine-tuning (SFT) only; mid, plain GRPO; dark, GRPO with a perception term (perception GRPO). Values are in Supplementary Table S15. **a,** Accuracy of the 4B reasoning model on test subsets 1 and 2 (the two subsets are not training replicates). Dashed line, the DNA+evidence model without reasoning on subset 1 (86.2%). Compared with SFT on the same variants (exact McNemar's test, unadjusted), plain GRPO gave $P = 7.3 \times 10^{-4}$ (subset 1) and $5.5 \times 10^{-5}$ (subset 2), and perception GRPO $P = 0.13$ and $0.037$. **b,** DNA contribution under embedding shuffle on subset 1: accuracy with intact DNA minus accuracy with shuffled DNA (pp). No plain-GRPO 1.7B model was trained. The 4B SFT contribution was $-0.1$ pp. Intact versus shuffled DNA (exact McNemar's test, unadjusted): 1.7B SFT and perception GRPO $P < 0.001$; 4B SFT $P = 1.0$, plain GRPO $P = 0.059$, perception GRPO $P = 0.17$. Embedding shuffle was not seeded. Error bars, 95% confidence intervals (a, Wilson; b, Wald of the paired difference).

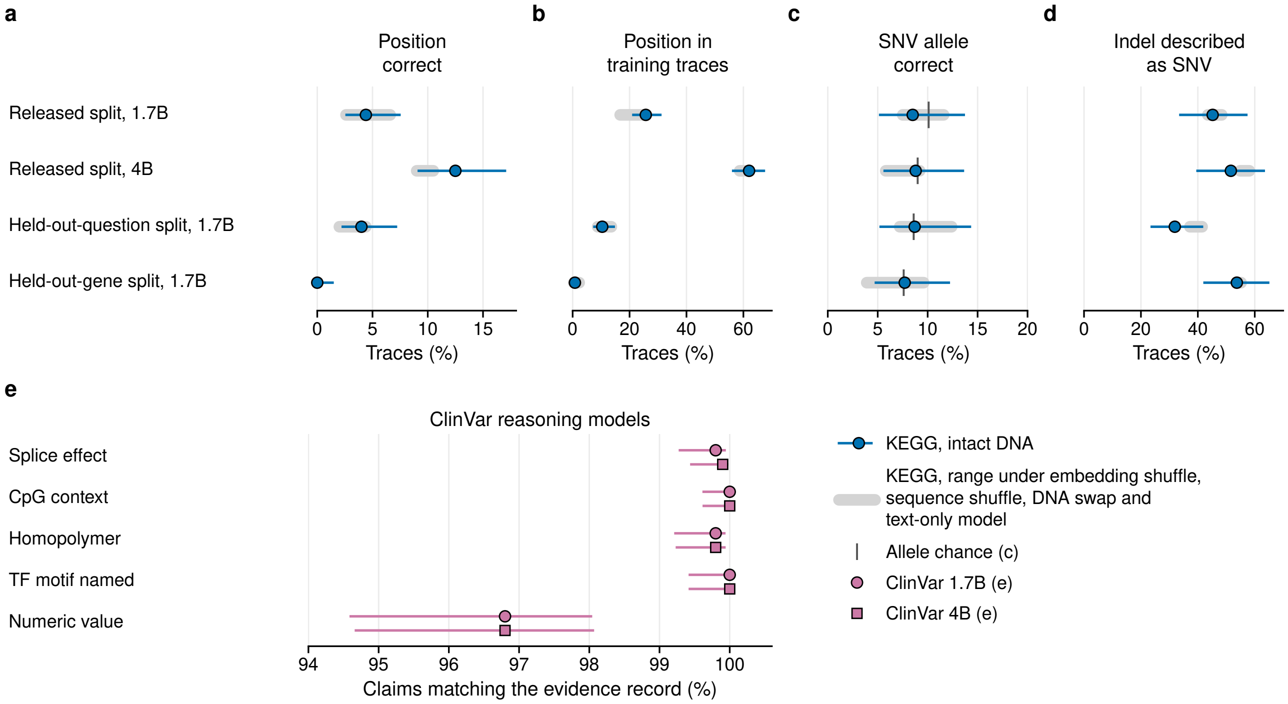


**Supplementary Fig. S2 | KEGG trace statements about the variant are similar under every DNA condition, and ClinVar trace statements match the evidence record. a to d,** Share of each KEGG reasoning model's own traces in which a statement holds: stated position correct (a), stated position found verbatim in training traces (b), stated SNV allele correct (c) and indel described as an SNV (d). Blue, intact DNA; grey bar, range (minimum to maximum) over embedding shuffle, sequence shuffle, DNA swap and the text-only model (no released-split text-only 4B model); grey ticks in c, allele chance level with intact DNA. Rows: released split, 1.7B and 4B models (n = 290 evaluation questions); held-out-question split (n = 294); held-out-gene split (n = 292); all models at the final checkpoint. The number of traces is the claim rate times the evaluation set size (questions for indels, SNVs for alleles): 242 to 276 traces stating a position (a, b), 137 to 217 stating an SNV allele (c) and 62 to 94 indels (d). No condition moved a statement rate from its intact-DNA value by more than 3.5 (a), 9.0 (b), 3.8 (c) or 9.6 pp (d); differences between conditions were not tested. Intact-DNA values are in Supplementary Table S14. **e,** ClinVar DNA+evidence reasoning models (circles, 1.7B; squares, 4B), intact DNA, 1,000-variant test subset: share of trace statements that match the evidence record in the prompt (n = 428 to 1,000 statements per row); the axis starts at 94%. Error bars, Wilson 95% confidence intervals. Values for every condition are in Supplementary Table S16.

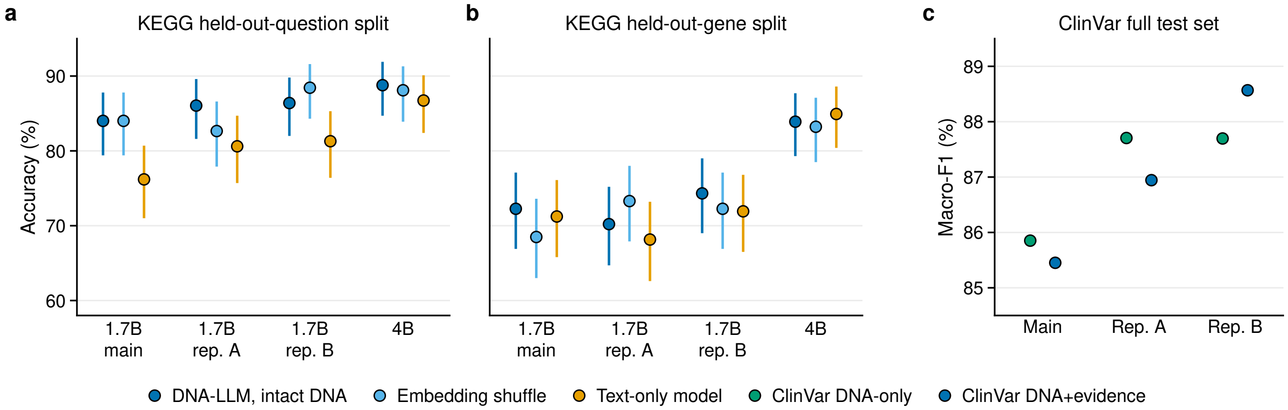


**Supplementary Fig. S3 | KEGG DNA contributions and ClinVar macro-F1 across training replicates. a,** KEGG held-out-question split (n = 294) and **b,** held-out-gene split (n = 292), sharing one y axis: accuracy of the DNA-LLM with intact DNA (blue) and with embedding shuffle (sky blue), and of the text-only model trained with the same seed (orange), for the main 1.7B model, 1.7B replicates A and B, and the 4B model. Error bars, Wilson 95% confidence intervals. Intact versus embedding shuffle (exact McNemar’s test, unadjusted), main model, replicates A and B, then 4B: $P$ = 1.0, 0.076, 0.26 and 0.73 (a); 0.13, 0.26, 0.47 and 0.77 (b). **c,** ClinVar macro-F1 on the full test set (n = 9,998) of the DNA-only (green) and DNA+evidence (blue) models at the final checkpoint: the main models and the replicates. Points are single-run estimates without intervals, because the panel shows the spread between training runs; gene-level bootstrap 95% CIs of the paired DNA+evidence minus DNA-only differences are in Supplementary Table S8.

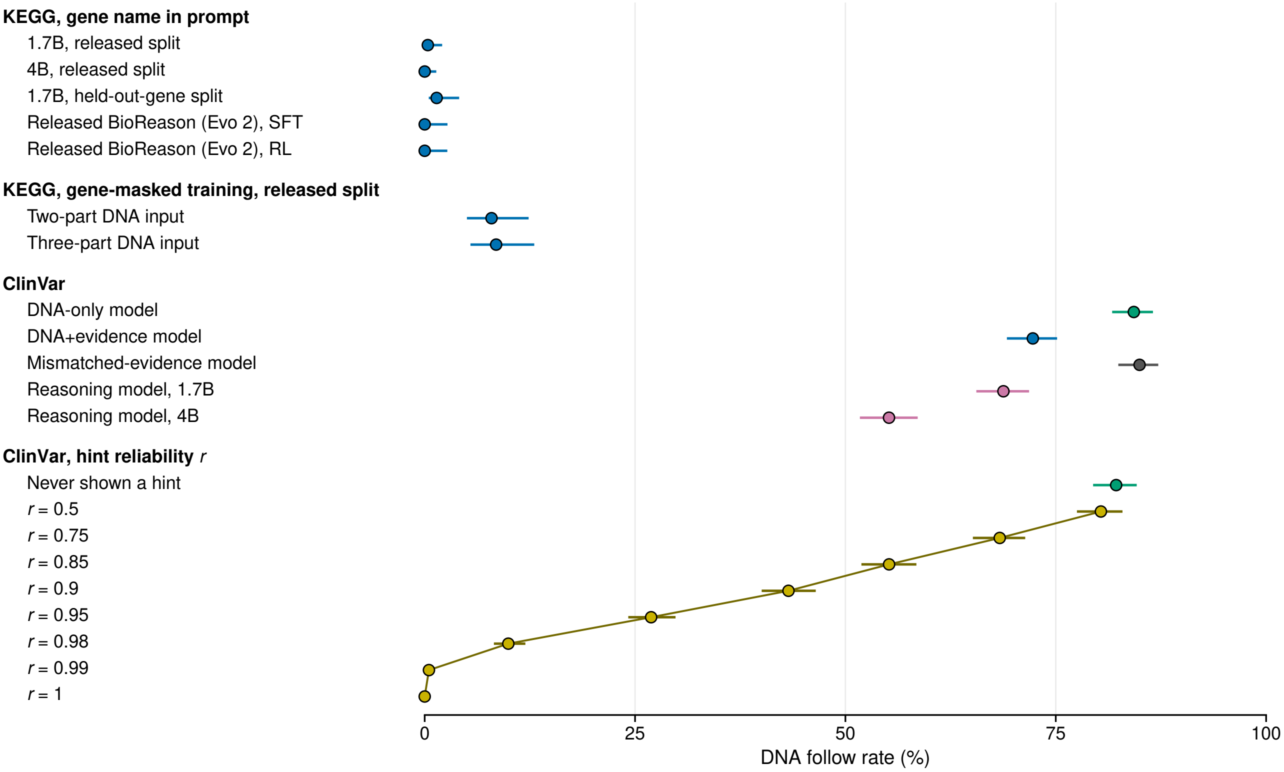


**Supplementary Fig. S4 | DNA follow rate across models in this study.** DNA follow rate under DNA swap: among examples answered correctly with intact inputs, the percentage whose answer changes to the label of the swapped-in DNA, which comes from another gene with a different label. Color indicates the model: blue, DNA and text in the prompt (KEGG DNA-LLMs, released BioReason (Evo 2) checkpoints, DNA+evidence models); green, DNA-only model; dark grey, mismatched-evidence model; purple, reasoning models; ochre, models trained with a hint of reliability $r$ (connected in order of $r$). ClinVar rows use the 1,000-variant test subset; every model is at its final checkpoint. Denominators: KEGG, 269, 275 and 211 (gene name in prompt), 138 and 139 of 145 held-out queries (released checkpoints), 214 and 212 (gene-masked training); ClinVar, 865 and 862 (DNA-only and DNA+evidence models), 871 (mismatched evidence), 836 and 801 (reasoning 1.7B and 4B); hint models, 836 (never shown a hint) and 825, 856, 886, 909, 955, 986, 991 and 1,000 ($r$ = 0.5 to 1). Values are in Supplementary Tables S3, S6, S7, S8 and S12; reasoning-model values are given in the main text. Error bars, Wilson 95% CIs.
